# *C. elegans* Argonautes are dynamic and modulate the trajectory of Orsay virus infection

**DOI:** 10.64898/2026.12.07.771851

**Authors:** Victoria G. Castiglioni, Isaac Martínez-Ugalde, Mathias S. Renaud, Grace McLinton, Antoine Barrière, Santiago F. Elena, Julie M. Claycomb

## Abstract

Viruses are often recognised and degraded by the RNA interference (RNAi) pathway and the Argonaute (AGO) proteins. Orsay virus (OrV), a positive sense RNA virus natural to *C. elegans*, replicates in intestinal cells and is degraded by the RNAi pathway. Even though we have a general understanding of the players involved in the antiviral RNAi response mounted to counteract OrV, we still lack mechanistic details about the process. In particular, we do not understand how the antiviral RNAi silencing complex is organised within cells and how dynamic the complex is throughout the infection. By using a combination of live-cell imaging and FISH, we describe how the localisation of AGO proteins changes throughout the infection, with primary and secondary AGO proteins localising only into bystander cells in the phase of maximum replication, and into infected cells at later time points, suggesting a transient viral induced repression mechanism. This was accompanied by an absence of AGO-enriched viral small interfering RNAs (vsiRNAs) at early stages, whilst vsiRNAs were enriched at later time points. At later time points, we described distinct somatic AGO complexes using proximity interaction mapping. These interactions, which were highly dependent on the infection status, highlight the diverse roles of AGO proteins. Progression of viral load in different AGO mutants indicated that these proteins do not act on viral degradation at early stages, but do so at later time points. Ultimately, AGOs were essential for healthspan and reproduction upon infection, and determined the outcome of the infection. Collectively, these results improve our understanding of the RNAi silencing complexes induced upon viral infection and highlight the complex and dynamic nature of the interactions between viruses and the RNAi pathway.

## INTRODUCTION

Argonaute (AGO) proteins are conserved across all domains of life and utilize DNA or RNA guides to target complementary DNA or RNA sequences^1^. In both eukaryotes and in prokaryotes, AGO proteins function as a defence system against foreign nucleic acids, as key players in RNA interference (RNAi). Apart from its role in defence, RNAi is also involved in endogenous genome and transcriptome homeostasis, ultimately regulating development, differentiation, and disease across different species^2^.

One common type of foreign nucleic acid is viral RNA. The mechanisms for sensing and regulating viral RNA vary across organisms and developmental contexts. For instance, in most mammalian cells, the interferon (IFN) response is a major antiviral immune mechanism. However, the IFN response has limited activity in undifferentiated cells. Instead, in these cells, RNAi takes over as the major antiviral mechanism, restricting viral replication. As cells differentiate, the antiviral capacity of RNAi is lost, and the IFN response assumes a dominant role in viral clearance^3–7^. Importantly, inactivation of the IFN response in differentiated cells leads to an activation of RNAi silencing, indicating that while RNAi may not be as commonly utilized in differentiated cells, it remains functional^7–9^. The arms-race between viruses and their hosts has led many viruses to develop counter-mechanisms to suppress RNAi pathways, called viral suppressors of RNA silencing (VSR). The mechanisms used by VSR proteins range from dsRNA sequestration and compartmentalization, to RNAi protein destabilization, among others^10^. The use of mutant viruses that are deficient in VSRs has revealed that RNAi is inactivated by VSRs in differentiated mammalian cells, as loss of VSRs results in a functional RNAi response^7–9^. Viruses have also evolved to highjack the RNAi pathway for their own benefit, with mammalian Ago2 enhancing the replication of hepatitis C virus and Venezuelan equine encephalitis virus^17,18^, and AGO proteins regulating genome splicing of HIV, ultimately being required for production of viral particles^11^.

In invertebrates, the RNAi pathway is one of the main innate immunity mechanisms. In *Drosophila melanogaster* and *Aedes aegypti*, the antiviral short-interfering (si)RNA pathway restricts viral replication, and knockdown or knockout of key RNAi components, such as Ago2, results in higher replication and pathogenesis^12^. Moreover, RNAi can function as a resistance mechanism which aids viral spread, as it modulates infection and supports the establishment of a persistent nonlethal infection, which allows viral transmission^13^.

The nematode *Caenorhabditis elegans* has been a major model system for understanding RNAi and sRNA pathways, including how RNAi pathways regulate viral infection. In *C. elegans*, there is an expanded repertoire of 19 AGO proteins that function with at least four types of endogenous sRNAs —miRNAs, piRNAs, 22G-RNAs, and 26G-RNAs— as well as sRNAs derived from exogenous sources, such as viral siRNAs (vsiRNAs)^14,15^. The most studied viral infection in *C. elegans*, and the only one caused by a natural virus, is that of Orsay virus (OrV)^16^. OrV is a positive sense RNA virus which most closely resembles the family of *Nodaviridae*. It encodes four proteins: an RNA dependent RNA polymerase (RdRP), a capsid protein, delta protein — which functions in viral egress — and a capsid-delta fusion protein — which is incorporated into the capsid^16–19^. OrV is recognised and degraded by the RNAi machinery, but the entirety of this pathway is not delineated^14,16^. What is known so far is that, upon identification of viral dsRNA by the dsRNA sensor/RIGI homolog, DRH-1, the endonuclease DCR-1 and dsRNA binding protein RDE-4, generate 23 nt long vsiRNAs^14,20^. These vsiRNAs are presumed to be loaded into the AGO RDE-1, as *rde-1* loss of function mutants fail to mount an efficient RNAi response^14,16^. However, direct evidence of RDE-1 loading vsiRNAs is lacking. The vsiRNA template can be pUGylated by a complex containing RDE-3, MUT-15, NYN-1, NYN-2, and RDE-8 and amplified by an RdRP module containing EKL-1, RRF-1 and MUT-16, promoting the generation of secondary 22 nt vsiRNAs with a G first nucleotide (22G vsiRNAs)^14,21^. The 22G vsiRNAs are loaded into secondary AGO proteins, with evidence pointing towards SAGO-2 as one major secondary AGO involved in this process^14,15,22^. However, there is no evidence of direct loading, and SAGO-2 loss of function animals have weaker phenotypes than RDE-1 loss of function^23^, suggesting redundancy among the secondary AGOs. Additional players are also involved in the antiviral RNAi pathway, such as RNAi spreading defective (RSD)-2 and RSD-6, the latter acting downstream of 22G vsiRNA production^24–26^, and RDE-12^27^.

A functional RNAi pathway is essential for OrV clearance, which in turn influences healthspan. Loss of function mutants of RDE-1, the most studied RNAi component, display increased pathogenesis and reduced lifespan^16,25^. Moreover, RNAi provides cross-protection against different OrV strains and determines the switch between the establishment of a latent and chronic infection^23^. However, infection protocols vary widely across the literature, with animals being infected at different developmental stages and assessed at singular post-inoculation time points that vary from study to study, which hinders a complete understanding of the role of the RNAi pathway in each step of the viral infection cycle. This is because the infection of OrV is dynamic, and inoculation at different developmental stages affects viral progression^22,23^. Further, despite our improving molecular understanding of the antiviral RNAi pathway in *C. elegans*, we lack information on how the RNAi silencing complex (RISC, composed minimally of AGO and sRNA) is organized throughout the different viral stages.

In this study we sought to characterise how the RISC is organised within infected cells, and assess the dynamics of the RISC throughout the infection. By using a combination of live-cell imaging and FISH, we describe a dynamic localisation pattern, with primary and secondary AGO proteins localising only to bystander cells in the phase of maximum replication, and to infected cells at later time points, suggesting a transient VSR mechanism. This was accompanied by an absence of AGO-bound viral small interfering RNAs (vsiRNAs) at the stage of maximum viral replication, while vsiRNAs were bound by host AGOs at later time points. Progression of viral load in different *ago* mutants indicated that these proteins do not induce viral degradation at early stages, but determine the outcome of the infection at later time points, switching the balance between the establishment of latent vs. chronic infections. We also identified distinct somatic sub-cellular locations at different stages of infection, reflective of dramatic cellular reorganization upon infection. Proximity interaction mapping allowed us to characterise the different complexes formed, highlighting the diverse roles of AGO proteins and identifying unexpected interactors upon infection. At late time points, we observed severe pathogenesis in RNAi mutants, indicating that clearance is essential for health-span. Collectively, these results improve our understanding of the RNAi silencing complexes induced upon viral infection, inform on antiviral intercellular communication mechanisms and highlight the complex and dynamic nature of the interactions between viruses and key components of the RNAi pathway.

## RESULTS

### SAGO-2, PPW-1, VSRA-1 and RDE-1 show increased levels in bystander cells during early infection

Several AGO genes are upregulated upon infection^22^, with SAGO-2, PPW-1 and VSRA-1 displaying the greatest upregulation (Fig. S1A). Although not upregulated, *rde-1* has been previously shown to be necessary to mount an efficient antiviral RNAi response^14,16^. For these reasons, we examined the localization of RDE-1, SAGO-2, PPW-1 and VSRA-1 at early infection time points, 8 and 12 hours post inoculation (hpi). We inoculated endogenously GFP-tagged RDE-1, SAGO-2, PPW-1 and VSRA-1 animals at the time of hatching using a highly concentrated stock in order to study a synchronous infection. At 8 and 12 hpi we examined the subcellular localization of these proteins using confocal microscopy. At 8 hpi, neither protein had increased expression upon infection (Fig. S1B). At 12 hpi, all four proteins had increased expression levels (Fig. 1A). GFP::RDE-1 was observed in small puncta and across the cytoplasm and had the smallest magnitude of change. GFP::SAGO-2, GFP::PPW-1 and GFP::VSRA-1 had a greater magnitude of change and accumulated across the cytoplasm and the apical membrane. Upregulation was mainly observed in the anterior intestinal cells (Fig. S1C), coinciding with the region where OrV is generally confined^22,28^.

**Figure 1.**
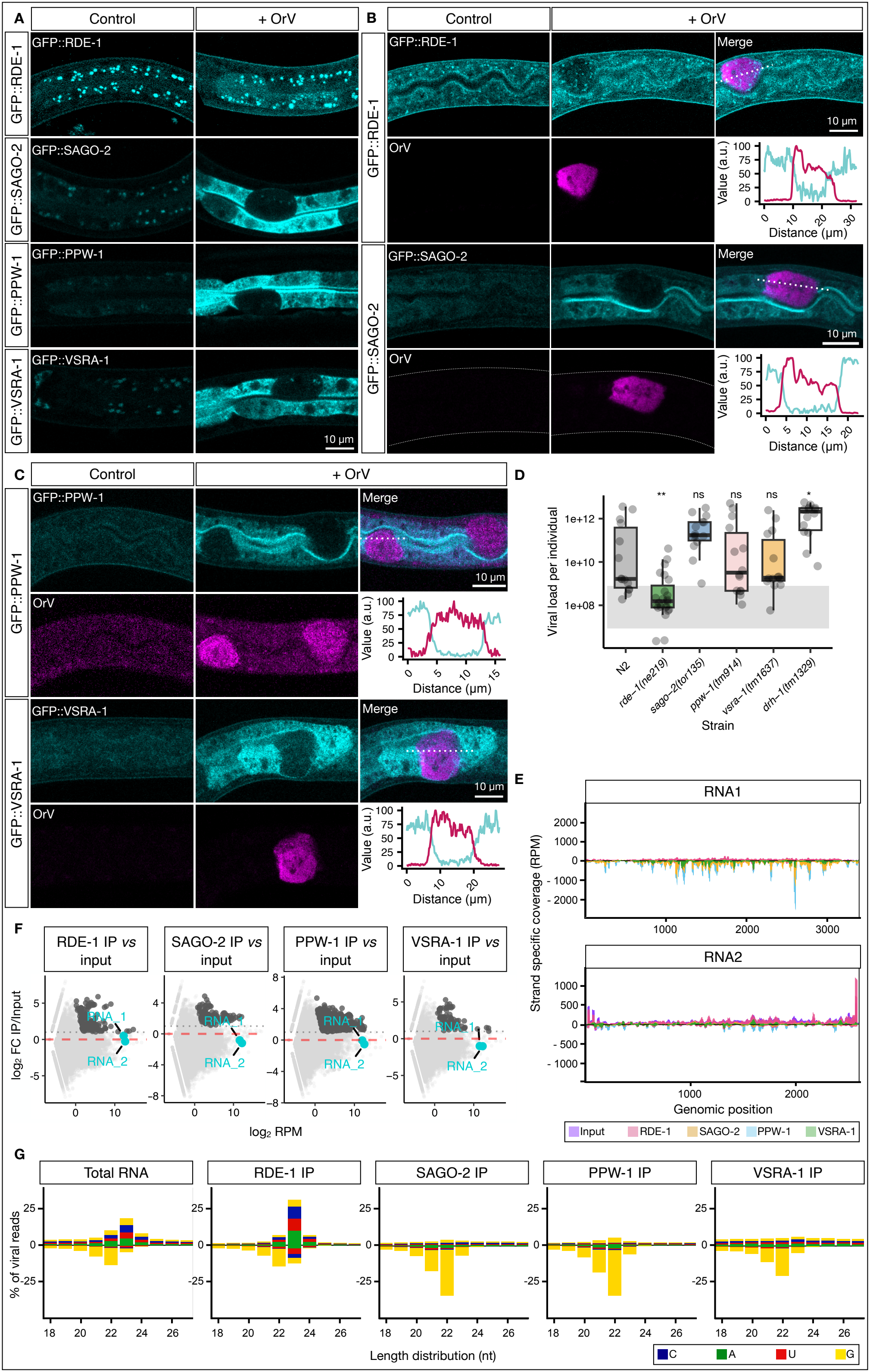
AGO proteins are upregulated in bystander cells at 12 hpi. (**A**) Localization of GFP tagged RDE-1, SAGO-2, PPW-1 and VSRA-1 in the intestine in absence (Control) or presence (+OrV) of OrV at 12 hpi in live animals. Images are maximum intensity projections. (**B-C**) Localization of GFP tagged RDE-1, SAGO-2, PPW-1 and VSRA-1 in cyan and OrV in magenta in the intestine in absence (Control) or presence (+OrV) of OrV at 12 hpi in fixed animals. Images are maximum intensity projections. Right bottom panel displays a quantification of GFP (AGO, cyan) and far-red (OrV, magenta) fluorescence intensity across one intestinal cell. (**D**) Viral load of individual animals determined by RT-qPCR at 12 hpi. The viral load by RT-qPCR was defined as copies of RNA2 in 1/10 of a single individual’s lysate. Central line of the boxplot represents the median and upper and lower edges represent the upper and lower quartiles. Whiskers extend to the most extreme observations within 1.5 × IQR from the quartiles. *n* = 14 replicates per strain, except for *rde-1(ne219)*, where *n* = 23 replicates. Horizontal gray box indicates the range values of controls (average ± 2×SD). (**E**) Distribution of vsiRNAs present at 12 hpi in total libraries and IPs of RDE-1, SAGO-2, PPW-1 and VSRA-1 along the viral genome. (**F**) MA plots of sRNAs (log_10_CPM vs. log_10_FC) after differential expression analysis of RDE-1, SAGO-2, PPW-1 and VSRA-1 IPs from infected animals at 12 hpi versus total sRNA libraries. (**G**) 5’ nucleotide and length distribution of aligned vsiRNAs present in total libraries and IPs of RDE-1, SAGO-2, PPW-1 and VSRA-1 at 12 hpi. The average of biological replicates is shown, with four replicates for total libraries and three for each AGO IP.

Given their similar expression patterns observed upon inoculation, we wondered if the different AGO proteins co-localized in specific subcellular regions. Using CRISPR-Cas9, we inserted mCherry in the endogenous loci of SAGO-2 to determine the degree of spatial overlap between SAGO-2 and RDE-1, PPW-1 and VSRA-1. We observed that SAGO-2 and PPW-1 displayed a more similar subcellular distribution than SAGO-2 and VSRA-1 or RDE-1 (Fig. S2), suggesting that different RISCs are formed upon viral infection.

Closer examination of GFP::RDE-1, GFP::SAGO-2, GFP::PPW-1 and GFP::VSRA-1 live imaging at 12 hpi indicated that the increased protein levels were not present in all intestinal cells, with one to two anterior intestinal cells showing no protein expression despite being surrounded by cells with high expression levels (Fig. 1A). Given that antiviral proteins are often downregulated in colonised cells^29,30^, we sought to test whether the cells with no AGO expression were infected. We inoculated animals expressing endogenously tagged AGOs at the time of hatching, and at 12 hpi we performed fluorescent *in situ* hybridization (FISH) targeting viral RNA under conditions that retained the endogenous GFP signal. We observed viral accumulation in the cells that displayed no AGO protein expression (Fig. 1BC), suggesting that RDE-1, SAGO-2, PPW-1 and VSRA-1 are repressed in virus infected cells during early infection.

We next asked whether these AGOs have functional antiviral roles at 12 hpi. To test this, we inoculated a loss of function point mutant of *rde-1(ne219)* and deletion mutants of *sago-2(tor135)*, *ppw-1(tm914)* and *vsra-1(tm1637)*. We also tested *drh-1(tm1329)* deletion mutant as a positive control of the effect of knocking out antiviral activity. We inoculated worm plates at the time of hatching and individual animals were taken at 12 hpi for reverse–transcription quantitative polymerase chain reaction (RT-qPCR), amplifying RNA2 to measure viral load. *drh-1* had a significant (adjusted *P* = 0.0206) increased viral load at 12 hpi, as previously reported^31^ (Fig. 1D). The single mutants of *sago-2, ppw-1* and *vsra-1* were indistinguishable from wild type (adjusted *P* > 0.1122), suggesting alternative functions at this time point. Lastly, *rde-1* displayed reduced viral load at 12 hpi (adjusted *P* = 0.0068), suggesting a direct pro-viral function. Alternatively, when RDE-1 is missing, its absence leads to compensation mechanisms which are less permissive for early viral replication, and/or the misregulation of RDE-1 endogenous targets results in a cellular environment that is less permissive for early viral replication.

Finally, we set out to identify the small RNAs associated with RDE-1, SAGO-2, PPW-1 and VSRA-1 at this point in the infection stage. We inoculated endogenously tagged RDE-1, SAGO-2, PPW-1 and VSRA-1 animals at the time of hatching and at 12 hpi we collected samples for AGO immunoprecipitation (IP) and small RNA library preparation. At this time point, vsiRNAs in input samples were abundant, with RNA1 having a higher abundance than RNA2 (Fig. 1E, S3 and S4). In the case of RNA1, we could observe both primary (23 nt) and secondary (antisense 22G). In the case of RNA2, most vsiRNAs were primary at this time point, reflecting differences in RNAi targeting of RNA1 and RNA2 at this time point. When looking at the vsiRNAs associated with each AGO, we observed that RDE-1 was bound to both sense and antisense vsiRNAs, as well as primary and secondary vsiRNAs. SAGO-2, PPW-1 and VSRA-1 were bound to antisense secondary vsiRNAs (Fig. 1G, S3 and S4). However, when performing an enrichment analysis between input and IP samples, no vsiRNA enrichment was observed for any AGO, indicating that the binding at this time point is at a low level (Fig. 1F). Overall, these results indicate that at 12 hpi, primary vsiRNAs of RNA1 and RNA2 and secondary vsiRNAs of RNA1 have been produced, suggesting asymmetry in vsiRNA production that contrasts total RNA abundance^22^. Moreover, these AGOs are only residually bound to vsiRNAs at this time point.

Altogether, these results indicate that RDE-1, SAGO-2, PPW-1 and VSRA-1 are upregulated in bystander cells at 12 hpi, where they form distinct RISCs. At this time point, they are not upregulated in virus infected cells, and consistent with this, they do not play a role in the early antiviral response and are not yet loaded with viral sRNAs.

### Different expression patterns and bound visRNAs are observed during an established infection

When inoculating after hatching, OrV load reaches a peak at 12 hpi and a stable phase, with lower viral load, at approximately 24 hpi^22^. This suggests that antiviral defense systems are actively clearing the virus at 24 hpi, which led us to ask whether AGO expression, localization, and sRNA association patterns may change over the course of the infection. To test this, we performed experiments similar to those described above, to examining the localization, cellular co-expression with viral transcripts, associated sRNAs and any antiviral effects of RDE-1, SAGO-2, PPW-1 and VSRA-1 at this time point.

We first inoculated endogenously GFP-tagged RDE-1, SAGO-2, PPW-1 and VSRA-1 animals at the time of hatching and examined their localization using confocal microscopy at 24 hpi. While their expression levels remained low in non-inoculated control animals, expression of RDE-1, SAGO-2, PPW-1 and VSRA-1 was dramatically upregulated upon infection. Unlike at 12 hpi, where the expression patterns were mostly cytoplasmic and apical, at 24 hpi we observed cytoplasmic, vesicular, punctuated, perinuclear, nuclear, nucleolar and apical subcellular localization patterns (Fig. 2AB), suggesting that RISCs are present, and potentially active, at multiple locations at this time point. Similar to what we observed at 12 hpi, upregulation was mostly confined to the anterior intestinal cells (Fig. S5), with posterior cells showing a smaller increase in levels than anterior cells.

**Figure 2.**
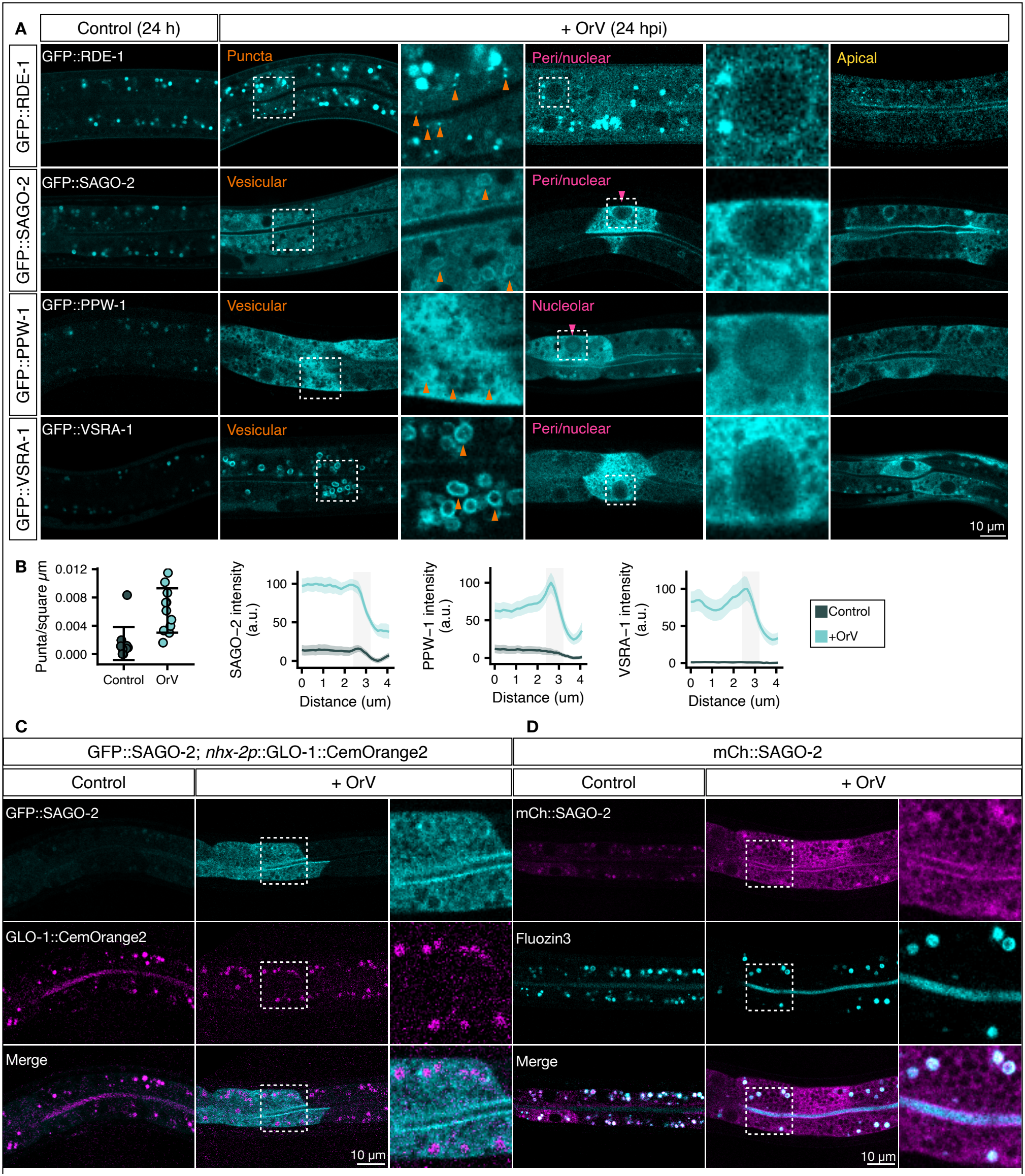
AGO protein expression pattern at 24 hpi and colocalization with Zinc storage. (**A**) Localization of GFP tagged RDE-1, SAGO-2, PPW-1 and VSRA-1 in the intestine in absence (Control) or presence (+OrV) of OrV at 24 hpi in live animals. Images are maximum intensity projections. Second and third columns show representative pictures of puncta and vesicular distribution, fourth and fifth column shows representative pictures of perinuclear, nuclear and nucleolar distribution, and sixth column shows representative pictures of apical localization. (**B**) Quantification of puncta and fluorescence intensity of GFP tagged RDE-1, SAGO-2, PPW-1 and VSRA-1 in control and infected animals. For puncta, error bars represent the standard deviation. For line graphs, lines represent the mean and shaded areas represent the standard error. *n* = 10 to 15 replicates per strain and condition. (**C**) Localization of GFP::SAGO-2 in cyan (top), GLO-1::CemOrange2 in magenta (middle), and merge of both channels (bottom) in the intestine in absence (Control) or presence (+OrV) of OrV at 24 hpi in live animals. Images are maximum intensity projections. Right column shows a close-up of +OrV. (**D**) Localization of mCh::SAGO-2 in magenta (top), Fluozin3 in cyan (middle), and merge of both channels (bottom) in the intestine in absence (Control) or presence (+OrV) of OrV at 24 hpi in live animals. Images are maximum intensity projections. Right column shows a close-up of +OrV.

We explored the diversity of RISC patterns in greater depth via two main ways: 1) comparing AGO localization patterns to markers for subcellular structures, namely vesicles, and 2) examining the localization patterns of other AGOs during infection, to determine whether these were distinct or generalized responses. First, to gain more insight into the nature of the vesicular structures we observed, we introduced different fluorescent marker strains into the GFP::SAGO-2 background (as a representative AGO): RAB-5, an early endosome marker; LGG-1 and SQST-1, autophagosome markers; SCPL-4, a mitochondrial marker; and GLO-1, a lysosome-related organelle (LRO) marker. While there was no association between SAGO-2 and RAB-5, LGG-1, SQST-1 and SCPL-4 (Fig. S6), we observed that some SAGO-2 coated vesicles had GLO-1 signal inside (Fig. 2C), suggesting that a portion of SAGO-2 localizes to LROs. As LROs are the primary site of zinc storage in *C. elegans*^32^, Zn^2+^ can aid in formation of RNA condensates^33^, and Zn^2+^ is necessary for the antiviral response against OrV^34^, we tested whether SAGO-2 coated, or surrounded, Zn^2+^ containing vesicles. Using Fluozin3 as a Zn^2+^ reporter, we observed that SAGO-2 surrounded Zn^2+^ containing vesicles (Fig. 2D), suggesting a link between the antiviral RNAi response and Zn^2+^.

Second, to gain a better understanding of RISC diversity and whether the localization patterns we observed above were general or specific, we examined the subcellular localization of the intestinal AGOs CSR-1, SAGO-1, NRDE-3, ALG-1, ALG-2, as well as WAGO-10, which is upregulated upon infection (Fig. S1A)^15,22^, along with the RdRPs RRF-1 and RRF-3, upon infection. We inoculated GFP or mKate endogenously tagged animals at the time of hatching and again examined AGO or RdRP localization using confocal microscopy. CSR-1 and SAGO-1 showed an increase in protein level upon infection, and ALG-1 and ALG-2 showed an increase in puncta, but the results were more subtle than for SAGO-1, PPW-2, VSRA-1 and RDE-1 (Fig. S7). The rest of the proteins did not show any visible difference. These results suggest that more AGO proteins are susceptible to differential expression upon viral infection, suggesting they may also play a role during the infection. However, the patterns observed for SAGO-2, PPW-1, VSRA-1 and RDE-1 are not generalizable.

Next we asked how much the patterns of these AGOs overlapped, by testing the degree of colocalization between mCherry::SAGO-2 with GFP::RDE-1, PPW-1 and VSRA-1 at 24 hpi. Consistent with the results at 12hpi (Fig. S2), we observed a more similar subcellular distribution for SAGO-2 and PPW-1 than for VSRA-1 or RDE-1 (Fig. S8), reinforcing the notion that mostly distinct RISCs are formed upon infection.

At this time point, we also did not observe cells with low AGO levels surrounded by cells with higher protein levels (Fig. 2A), suggesting that the AGO repression in infected cells may have been a transient mechanism. To test this, we examined the co-expression of GFP::SAGO-2 and OrV by inoculating endogenously tagged animals at the time of hatching and performing FISH targeting viral RNA in conditions that retained endogenous GFP expression at 24 hpi. Here, we clearly observed viral accumulation in cells that had comparable AGO protein expression to bystander cells (Fig. 3A), suggesting that the repression of AGO expression was indeed a transient mechanism.

**Figure 3.**
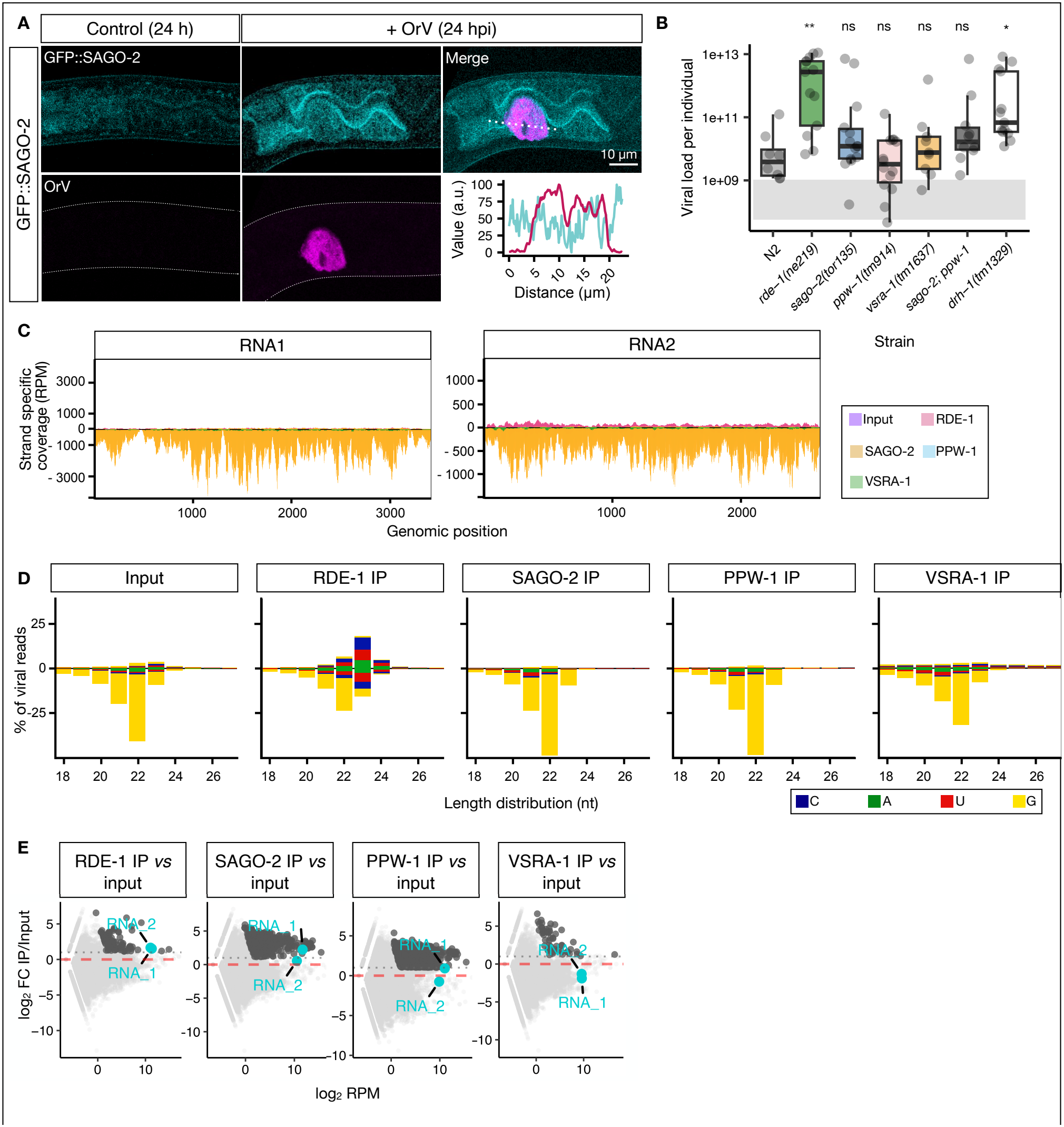
AGO proteins localize to infected cells at 24 hpi and are bound to vsiRNAs. (**A**) Localization of GFP tagged SAGO-2 in cyan and OrV in magenta in the intestine in absence (Control) or presence (+OrV) of OrV at 24 hpi in fixed animals. Images are maximum intensity projections. Right bottom panel displays a quantification of GFP (AGO, cyan) and far-red (OrV, magenta) fluorescence intensity across one intestinal cell. (**B**) Viral load of individual animals determined by RT-qPCR at 24 hpi. The viral load by RT-qPCR was defined as copies of RNA2 in 1/10 of a single animal’s lysate. Central line of the boxplot represents the median and upper and lower edges represent the upper and lower quartiles. Whiskers extend to the most extreme observations within 1.5 × IQR from the quartiles. *n* = 14 replicates per strain, except for *drh-1(tm1329)* and *rde-1(ne219)* where *n* = 13 replicates; *vsra-1(tm1637)*, where *n* = 9 replicates; and N2, where *n* = 8 replicates. Horizontal gray box indicates the range values of controls (average ± 2×SD) (**C**) Distribution of viral sRNAs present at 24 hpi in total libraries and IPs of RDE-1, SAGO-2, PPW-1 and VSRA-1 along the viral genome. (**D**) 5’ nucleotide and length distribution of aligned vsiRNAs present in total libraries and IPs of RDE-1, SAGO-2, PPW-1 and VSRA-1 at 24 hpi. The average of biological replicates is shown, with four replicates for total libraries and three for each AGO. (**E**) MA plots (log_10_CPM vs. log_10_FC) after differential expression analysis of RDE-1, SAGO-2, PPW-1 and VSRA-1 IPs from infected animals at 24 hpi against total libraries.

We next asked whether these AGOs have functional antiviral roles at 24 hpi. To test this, we used the same mutants as above and again performed RT-qPCR against RNA2 on worms infected at hatching, and harvested at 24 hpi. We observed increased viral load in the positive control *drh-1(tm1329)* (adjusted *P =* 0.0256) and in *rde-1(ne219)* (adjusted *P =* 0.0066) animals (Fig. 3B), indicating that *rde-1* is necessary for the antiviral response once the infection is established. The other tested mutants did not show an increased viral load at this time point (adjusted *P >* 0.3942), suggesting redundancy or alternative functions during infection.

We then set out to identify the sRNAs associated with RDE-1, SAGO-2, PPW-1 and VSRA-1 at 24 hpi. For this, we inoculated endogenously GFP-tagged RDE-1, SAGO-2, PPW-1 and VSRA-1 animals at the time of hatching and collected samples at 24 hpi for AGO IP and sRNA library preparation. At this time point, vsiRNAs in input samples were less abundant than at 12 hpi (Fig. 3C, S3 and S4). Moreover, secondary vsiRNAs made up the majority of the vsiRNAs at 24 hpi. When looking at the vsiRNAs associated with each AGO, RDE-1 was bound to primary and secondary vsiRNAs of RNA1 and RNA2. SAGO-2, PPW-1 and VSRA-1 were mainly bound to secondary vsiRNAs (Fig. 3D, S3 and S4). When assessing the genomic position of the detected vsiRNAs, we observed a mostly-uniform distribution across the viral genome (Fig. 3C). When performing an enrichment analysis between input and IP samples, we observed enrichment of vsiRNAs in RDE-1 and SAGO-2 IPs (Fig. 3E). In the case of RDE-1, both RNA1 and RNA2 were enriched in the IPs, whilst only RNA1 was enriched in SAGO-2’s IP. Given that PPW-1 and VSRA-1 had no OrV enrichment, and that endogenous siRNAs made up the majority of AGO associated sRNAs, we performed a functional enrichment analysis (FEA). The FEA was carried out on the enriched sRNAs antisense to coding genes. We found that PPW-1 and SAGO-2 were mainly bound to genes in the biological processes ‘defence response’ and ‘innate immune response’ (Table S1), suggesting that PPW-1 and SAGO-2 regulate the expression of defence responses during the infection. Overall, these results indicate that secondary vsiRNAs are predominant at 24 hpi, and that RDE-1 and SAGO-2 are actively involved in antiviral defense via the RNAi pathway at 24 hpi, with PPW-1 and SAGO-2 also regulating the defence response through endogenous gene regulation.

Altogether, these results indicate that multiple RISCs are formed in an established infection, and that AGO proteins can localize to many subcellular localizations, including LROs and the nucleus, suggesting dramatic cellular reorganization upon infection. Whilst only the *rde-1* mutant resulted in an increased viral load, RDE-1 and SAGO-2 were bound to viral sRNAs at this time post infection, and PPW-1 and SAGO-2 regulated the expression of innate immunity genes.

### Upregulation of SAGO-2 is dependent on RDE-1 and DRH-1, but not exoRNAi

DRH-1 activates the antiviral RNAi cascade and a transcriptional response, called the intracellular pathogen response (IPR), which influences the expression of many genes with immune functions^14,35^. We thus wondered whether DRH-1 would be upstream of SAGO-2 too, either through its transcriptional role or through activating RNAi. To test this, we crossed GFP::SAGO-2 to *drh-1*(*tm1329*), inoculated the animals upon hatching and examined GFP::SAGO-2 localization using confocal imaging at 12 and 24 hpi. We observed that GFP::SAGO-2 had high levels in a wild-type background at 12 hpi, but that in a *drh-1*(*tm1329*) background levels remained low (Fig. 4AB). At 24 hpi, GFP::SAGO-2 had high levels in a wild-type background, and moderate levels in a *drh-1*(*tm1329*) background. We next wondered whether DRH-1 could act upstream of SAGO-2 through its role as a transcriptional activator or through activating the antiviral RNAi cascade. To distinguish between these two options, we crossed GFP::SAGO-2 to *rde-1(ne219)*, which would only abrogate the antiviral RNAi cascade. We inoculated the animals upon hatching and examined GFP::SAGO-2 localization using confocal imaging at 12 and 24 hpi. We observed that GFP::SAGO-2 had high levels in a wild-type background at 12 hpi, but that in a *rde-1(ne219)* background levels remained low (Fig 4AB). At 24 hpi, GFP::SAGO-2 had high levels in a wild-type background, and moderate levels in a *rde-1(ne219)* background. These results suggest that DRH-1 and RDE-1 are necessary for SAGO-2’s increased levels, and that DRH-1’s role upstream of the RNAi pathway is necessary for SAGO-2 increased levels. However, we cannot discard that DRH-1 also increases SAGO-2 transcripts, as SAGO-2 is transcriptionally activated upon infection (Fig. S1A), and that the protein could be degraded in the *rde-1(ne219)* background, due to unavailable siRNAs to bind.

**Figure 4.**
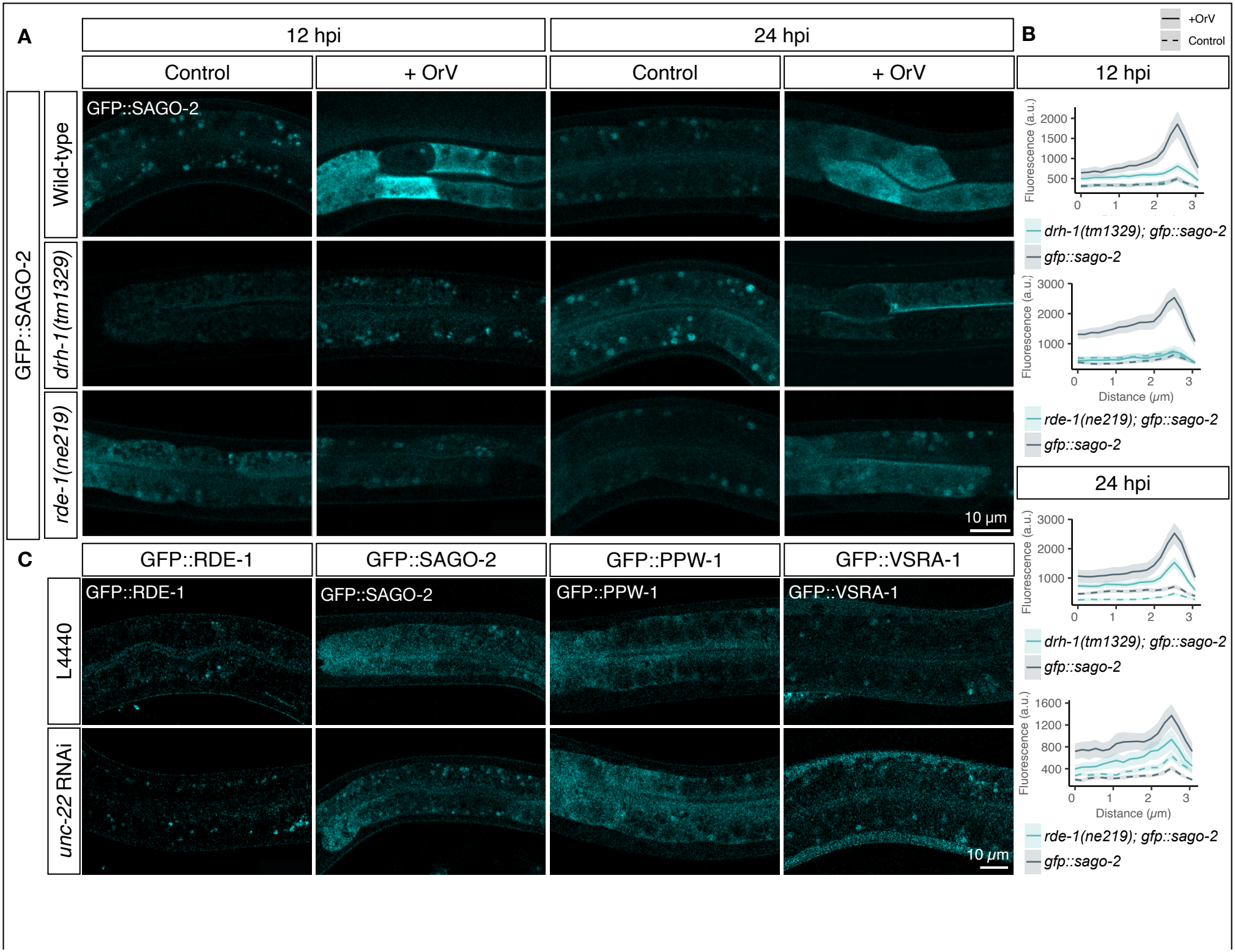
SAGO-2 up regulation is partly dependent on drh-1 and rde-1 and not on exoRNAi. (**A**) Localization of GFP::SAGO-2 in wild-type (top), *drh-1(tm1329)* (middle) and *rde-1(ne219)* (bottom) animals in the intestine in absence (Control) or presence (+OrV) of OrV at 12 (left) and 24 hpi (right) in live animals. Images are maximum intensity projections. (**B**) Quantification of fluorescence intensity of GFP::SAGO-2 in wild-type (grey) and *drh-1(tm1329)* and *rde-1(ne219)* (cyan) at 12 (top) and 24 hpi (bottom). Lines represent the mean and shaded areas represent the standard error. *n* = 9 to 15 replicates per strain and condition. (**C**) Localization of GFP tagged RDE-1, SAGO-2, PPW-1 and VSRA-1 in the intestine in absence (L4440) or presence (*unc-22* RNAi) of exoRNAi stimuli at 24 hpi in live animals.

Next, we wondered whether any exogenous RNA would be sufficient to increase AGO levels, as observed under OrV infection. To test this, we turned to exoRNAi, exposing recently hatched GFP::RDE-1, GFP::SAGO-2, GFP::PPW-1 and GFP::VSRA-1 animals to either an empty vector control (L4440) or to *unc-22* RNAi. We observed that levels of GFP::RDE-1, GFP::SAGO-2, GFP::PPW-1 and GFP::VSRA-1 remained constant 24 hours after exposure to an empty vector control (L4440) or to *unc-22* RNAi (Fig. 4C), suggesting that exoRNAi does not result in increased accumulation of RDE-1, SAGO-2, PPW-1 and VSRA-1 within this timeframe, and that the responses we observed to the virus are part of a specific anti-viral response.

### Proximity interaction networks of AGO proteins reveal dyamic networks

Our AGO localization data, in which AGOs localize to multiple different subcellular compartments, suggest that different types of RISCs are formed during infection, or at least that the different localization patterns of AGOs would be influenced by different protein interactors. We chose *in vivo* TurboID proximity labelling as an ideal approach to define such interactors during infection. To identify the proximal interactors of RDE-1, SAGO-2, PPW-1 and VSRA-1, we generated a strain containing TurboID::antiGFP nanobody under the control of the *vha-6* intestinal promoter to perform indirect TurboID. We crossed this strain to the GFP tagged RDE-1, SAGO-2, PPW-1 and VSRA-1 and performed proximity labelling and mass spectrometry experiments at 24 hpi. In these experiments, the biotin source was provided by the food, *Escherichia coli* OP50, and therefore biotin labeling could occur from the moment the *vha-6* promoter is active and the AGO proteins are expressed. We performed experiments in triplicate, using an expression matched, intestinal expressed “TurboID nanobody-only” strain as well as wild-type (N2) animals as controls. We first compared all experimental data sets to N2 using SAINT (Significance Analysis of INTeractome) analysis to remove endogenously biotinylated proteins, and then used data from the TurboID nanobody-only strain to subtract non-specific labelling that could occur due to differences in AGO abundance. With this approach, we established a set of high confidence interactors for each AGO (Table S2, Fig. S9).

Comparing the interactors of control and infected animals, we first noticed that the networks changed considerably upon infection, with only 20% for RDE-1, 12% for SAGO-2, 2% for PPW-1 and 9% for VSRA-1 of interactors appearing in control and infected networks (Fig. 5A, S10). Moreover, the networks formed by the AGOs in control and in infected animals shared few interactors, with the control network having only 10 % (53/539) of the interactors appearing in more than one AGO, and the infected network having 6 % (27/424) of interactors appearing in more than one AGO (Fig. 5B). Altogether, these results indicate that each AGO forms its own RISC-proximal interaction network, that in control conditions there is more overlap between RISCs than upon infection, and that infection vastly remodels these complexes.

**Figure 5.**
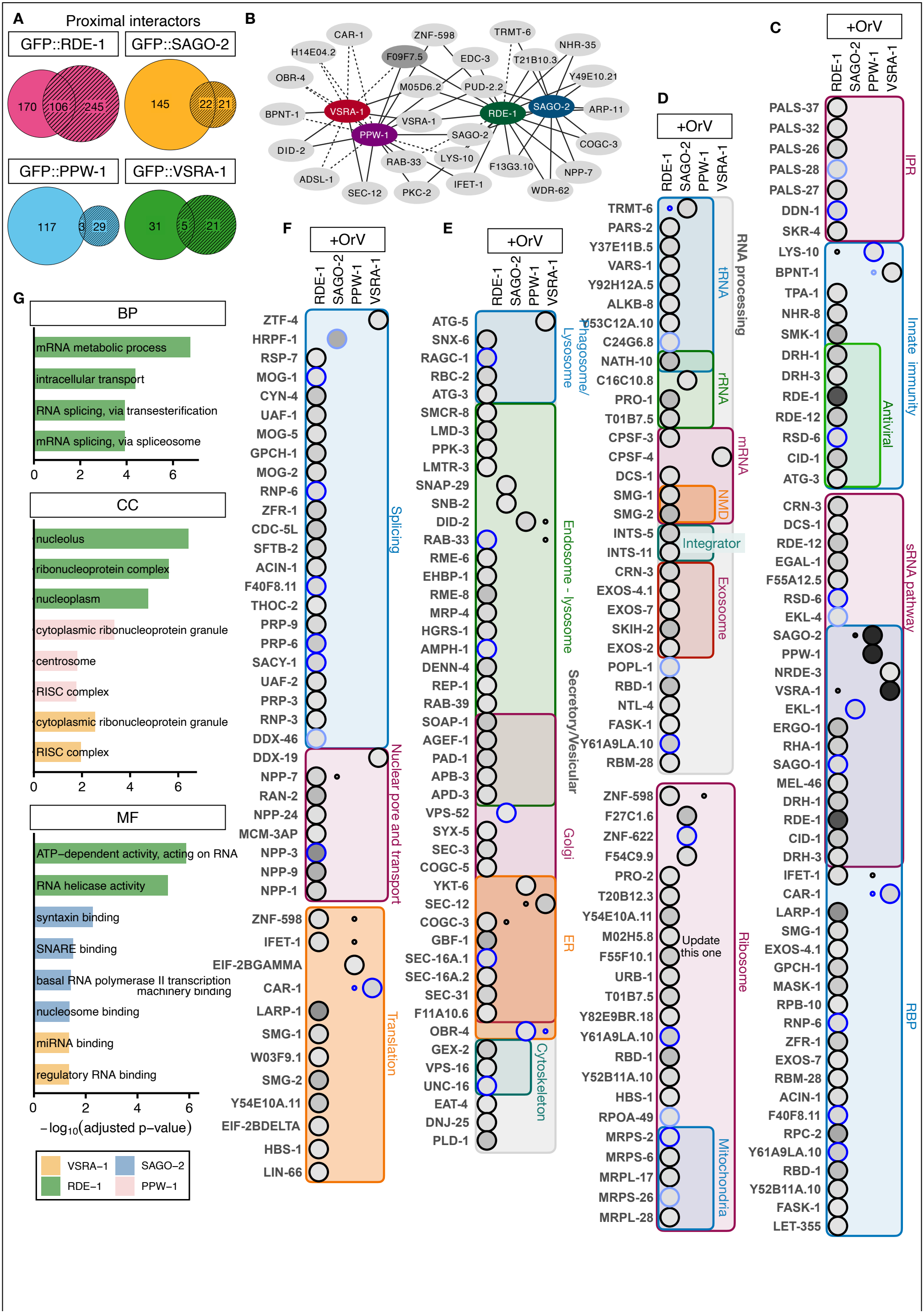
TurboID labelling of AGO proteins reveals dynamic proximal protein interaction networks. (**A**) Proximal interactors of RDE-1, SAGO-2, PPW-1 and VSRA-1 in absence (Control, solid circles) or presence (+OrV, striped circles) of OrV at 24 hpi. (**B**) Proximal interactors of more than one AGO +OrV. Light grey indicates interaction with two AGO, dark grey indicates interaction with three AGO. The BFDR is indicated by solid (less than or equal to 0.01) or dashed (between 0.02 and 0.05) lines. (**C-F**) Dot plot of manually curated sets of AGO +OrV TurboID data. The average spectral count is represented by the node color intensity and size, and the BFDR by edge colour intensity. A proximal interactor may be observed in more than one category because of functional overlap between categories. Additional protein categories and full networks are found in supplemental figures. (**G**) Functional enrichment of proximal interactors of AGO +OrV, manually curated to reduce redundancy of overlapping enrichments. Biological process (BP, top), cellular compartment (CC, middle) and molecular function (MF, bottom). Full list is found in supplemental Table S1.

Focusing on RDE-1 during infection, which had the greatest number of proximal interactors, we noticed that the antiviral proteins DRH-1, DRH-3^14^, RDE-12^27^, RSD-6^24^, CID-1^36^ and ATG-3^37^ were among RDE-1’s proximal interactors (Fig. 5C). Closer examination of RDE-1 and DRH-1 using a strain that overexpressed both proteins indicated a high degree of colocalization at 24 hpi, both in control and infected animals (Fig. 6A). Multiple proteins associated with sRNA pathways were also among RDE-1’s proximal interactors upon infection, such as ERGO-1, RHA-1, MEL-46 and VSRA-1, as were multiple IPR genes^38^ including, DDN-1, PALS-26, PALS-27, PALS-28, PALS-32, PALS-37 and SKR-4.

**Figure 6.**
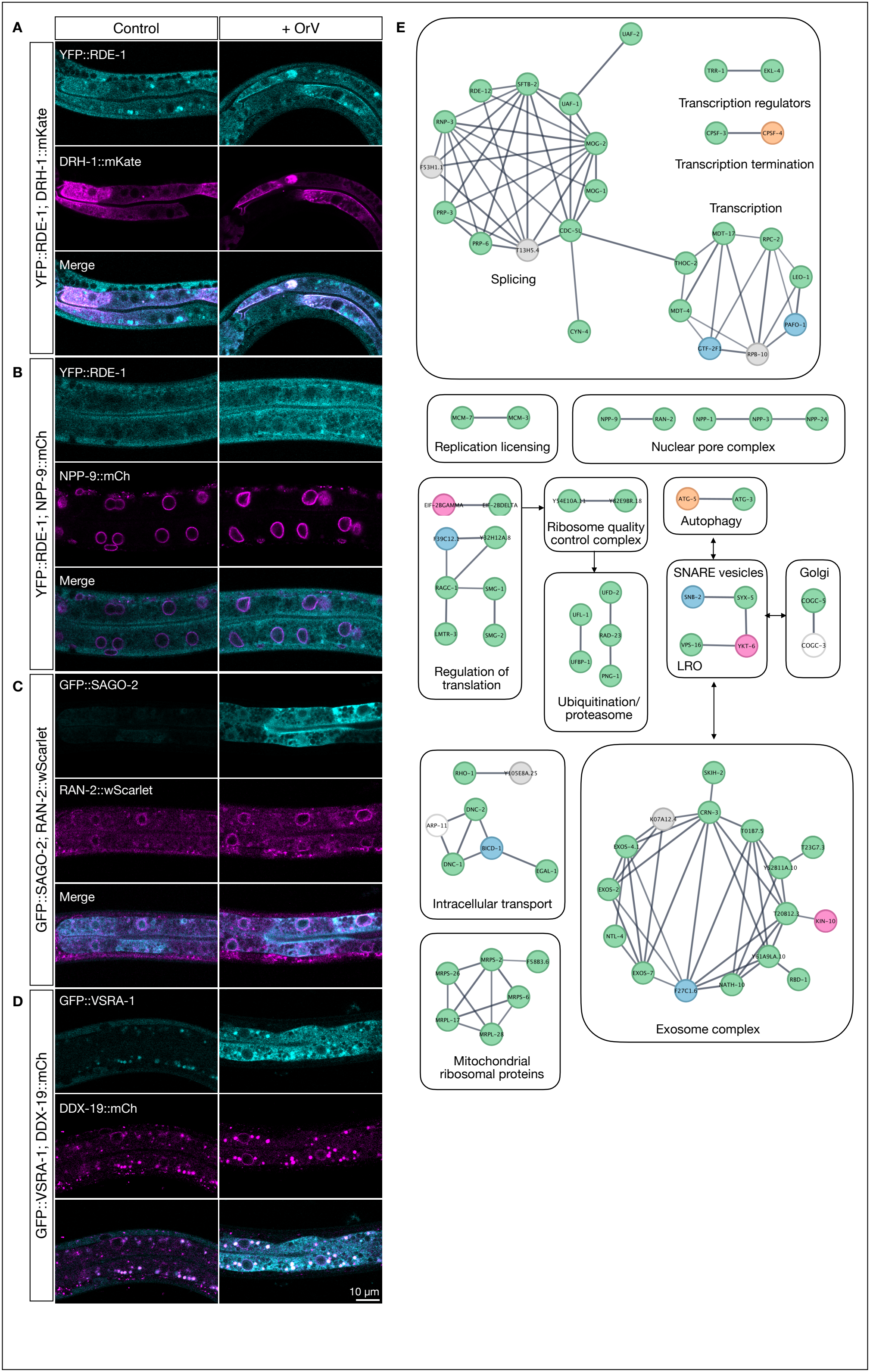
Proximal interactors and AGO baits are coexpressed and colocalize. (**A**) Localization of YFP::RDE-1 (cyan, top), DRH-1::mKate (magenta, middle) and merge of both channels (bottom) in the intestine in absence (Control) or presence (+OrV) of OrV at 24 hpi in live animals. Images are maximum intensity projections. (**B**) Localization of YFP::RDE-1 (cyan, top), NPP-9-1::mCherry (magenta, middle) and merge of both channels (bottom) in the intestine in absence (Control) or presence (+OrV) of OrV at 24 hpi in live animals. Images are maximum intensity projections. (**C**) Localization of GFP::SAGO-2 (cyan, top), RAN-2::wScarlet (magenta, middle) and merge of both channels (bottom) in the intestine in absence (Control) or presence (+OrV) of OrV at 24 hpi in live animals. Images are maximum intensity projections. (**D**) Localization of GFP::VSRA-1 (cyan, top), DDX-19::mCh (magenta, middle) and merge of both channels (bottom) in the intestine in absence (Control) or presence (+OrV) of OrV at 24 hpi in live animals. Images are maximum intensity projections. (**E**) STRING network of +OrV proximal interactors with confidence > 0.7 and experimental confidence > 0.7. Node color represents the proximal interactor of each protein: green for RDE-1, blue for SAGO-2, pink for PPW-1 and orange for VSRA-1.

A number of proteins within RDE-1 +OrV proximity interactome had functions associated diverse types of RNA processing, such as tRNA, rRNA and mRNA processing (Fig. 5D). Accordingly, ‘mRNA metabolic process’ was the Biological Process most highly enriched (Fig. 5G, Table S1). Of note, we observed SMG-1 and SMG-2, involved in nonsense mediated decay^39,40^, INTS-5 and INTS-11, part of the integrator complex^41^, and several proteins from the exosome, suggesting RDE-1 could associate with these complexes and pathways to target RNA for degradation (Fig. 5D, 6E). This association could have relevant functional implications, as RDE-1 is not thought to degrade targets on its own^42,43^. We also observed UAF-1, which is predicted to interact with RDE-3^21^, a component of the pUGasome necessary for antiviral RNAi/vsiRNA production, as another RDE-1 proximal interactor, suggesting a link between the primary RISC and the pUGasome.

RDE-1 also associated with proteins in secretory and vesicular pathways, including proteins in the endosome-lysosome-phagosome complex, and Golgi, ER and cytoskeleton proteins with links to secretion (Fig. 5E, 6E). These proximal interactors include LRO regulators, such as VPS-16, APB-3 and APD-3, and the autophagosome regulator with antiviral functions ATG-3. We also observed proteins implicated in ER homeostasis and IRE-1-dependent UPR activation, such as UFL-1 and UFBP-1, and proteins implicated in ER-associated degradation (ERAD), such as PNG-1, UFD-2 and ECPS-1, which act together with RNAi to preserve ER homeostasis and function during viral infection^44^. Related to this, ‘intracellular transport’ was among the most enriched Biological Processes (Fig. 5G, Table S1).

We also observed a substantial number of splicing proteins in RDE-1 proximal interactome, as well as significant enrichment of the biological processes ‘RNA splicing via transesterification’ and ‘mRNA splicing via spliceosome’ (Fig. 5FG, 6E, Table S1). When looking at these protein’s homologs, we noticed they belong to multiple spliceosome complexes, namely B, Bact and C complexes. These results suggest RDE-1 enters the nucleus, where it interacts with splicing components. Congruently, the cellular compartments (CC) ‘nucleolus’ and ‘nucleoplasm’ were among the most significant, along with the nuclear pore components MEL-26, NPP-1, NPP-3, NPP-7, NPP-9, NPP-24 and RAN-2. Closer examination of RDE-1 and NPP-9 using fluorescent tags and live imaging at 24 hpi confirmed enrichment of RDE-1 in association with the nuclear pore (Fig. 6B). Collectively, these results suggest RDE-1 shuttles between the cytoplasm, the nucleus, and the nucleolus, where it associates with nuclear and splicing proteins upon infection.

The proximal interaction network of SAGO-2 had a smaller number of interactors. In control conditions, we observed some of the same functional enrichments as the RDE-1 network, such as ‘mRNA splicing via spliceosome’ and ‘nucleolus’ (Table S1). Among the nuclear-associated proteins was RAN-2, which localises to the perinuclear region. Live imaging of RAN-2::wScarlet and GFP::SAGO-2 at 24 hpi indicated colocalization of both proteins at the perinuclear region in control and infected conditions, and highlighted SAGO-2 perinuclear enrichment upon infection (Fig. 6C). Infection also resulted in enrichment of the Syntaxin and SNARE proteins SNAP-29, SNB-2 and VPS-52, and the molecular functions (MF) ‘Syntaxin binding’, ‘SNARE binding’ and ‘SNAP receptor activity’. Syntaxin and SNARE proteins mediate intracellular trafficking and membrane fusion, and are often hijacked by viruses for entry, trafficking and release, or used by host cells to restrict infection^45,46^. SNAP receptors are crucial for the intracellular replication of certain viruses, particularly enteroviruses, as they facilitate the formation of viral replication organelles^47^. The presence of these proteins in SAGO-2 proximal interactome, and the enrichment of these three categories upon infection, suggest these pathways may be activated and functionally relevant to AGO activity upon OrV infection.

Both PPW-1 and VSRA-1 interactor networks had fewer interactors, and displayed functional enrichment of ‘cytoplasmic ribonucleoprotein granule’ and ‘RISC complex’ upon infection. PPW-1 most enriched interactor was SAGO-2, concordant with the high co-localization levels of these two proteins (Fig. S2 and S8). The PPW-1 proximal interaction network upon infection also contained centrosomal components CDK-1, CAR-1 and LET-92 and proteins involved in translation regulation: ZNF-598, which recognizes ribosome stalling, IFET-1 and EIF-2BGamma, which are involved in translation initiation, and CAR-1, which is downstream of stalled ribosomes.

VSRA-1 proximal interaction network upon infection highlighted the nuclear AGO NRDE-3, suggesting that either VSRA-1 enters the nucleus upon infection, as NRDE-3 is predominantly present in the nucleus, or that it interacts with NRDE-3 during NRDE-3 cytoplasmic loading. VSRA-1 perinuclear localization suggests the latter. In agreement with this, colocalization analysis of GFP::VSRA-1 and the D-granule component DDX-19::mCh indicated enrichment of both proteins in the perinuclear region (Fig. 6D)

The proteins that appeared in most networks, regardless of infection status, were the RNA processing protein TRMT-6 and the uncharacterized protein T21B10.3, which were in 5/8 networks, as well as the sRNA associated protein and eIF4E transporter, IFET-1, the ER-Golgi protein COGC-3 and the endosomal protein RME-8, which appeared in 4/8 networks, suggesting strong interactions between these proteins and RISCs in soma.

Altogether, these results inform on the networks formed by the somatic AGOs, both in control conditions and upon viral infections. The networks were highly susceptible to rearrangement upon infection, suggesting a high degree of adaptability to changing cellular conditions. Antiviral, IPR, secretory and splicing proteins were among the proximal interactors, allowing us to form a more complete picture of the roles of the somatic AGOs.

### SAGO-2 and PPW-1 are redundantly required at later infection time points

We observed dynamic roles for the AGOs at 12 and 24hpi. We were curious about their roles at late infection points (40, 48 and 72 hpi), when viral levels are lower due to active antiviral clearance mechanisms^22,23,31^. We started by examining the localization of these proteins at 40 hpi. We inoculated endogenously GFP-tagged RDE-1, SAGO-2, PPW-1 and VSRA-1 animals at the time of hatching and examined their localization using confocal microscopy. We observed subcellular localization and levels that were similar to wild-type for GFP::RDE-1 (Fig. 7A). GFP::SAGO-2, GFP::PPW-1 and GFP::VSRA-1, conversely, still had increased levels.

**Figure 7.**
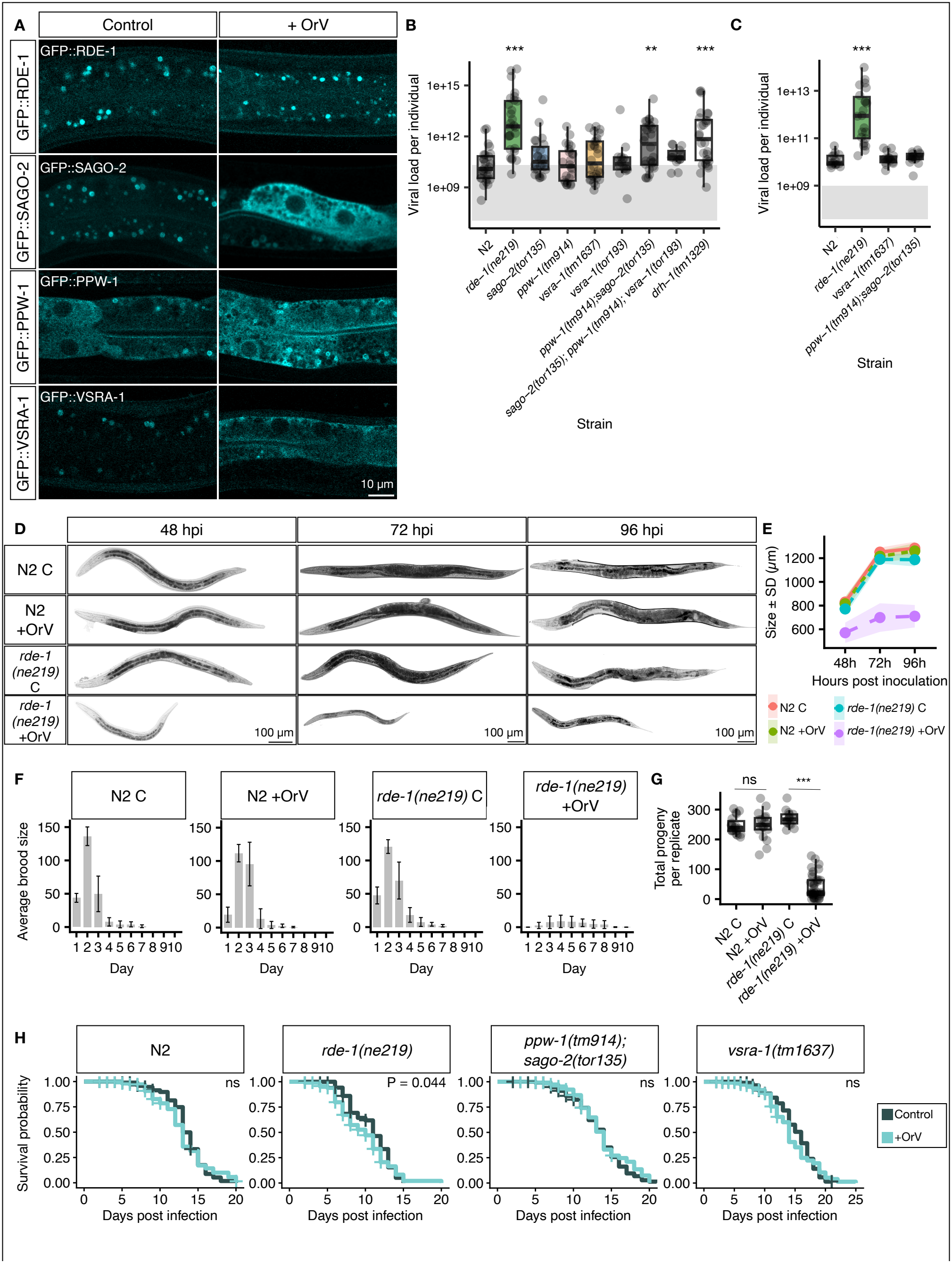
SAGO-2, PPW-1 and RDE-1 are required during late infection and for healthy ageing. (**A**) Localization of GFP tagged RDE-1, SAGO-2, PPW-1 and VSRA-1 in the intestine in absence (Control) or presence (+OrV) of OrV at 40 hpi in live animals. Images are maximum intensity projections. (**B-C**) Viral load of individual animals determined by RT-qPCR at 48 hpi (B) and 72 hpi (C). The viral load by RT-qPCR was defined as copies of RNA2 in 1/10 of a single individual’s lysate. Central line of the boxplot represents the median and upper and lower edges represent the upper and lower quartiles. Whiskers extend to the most extreme observations within 1.5 × IQR from the quartiles. *n* = 28 replicates per strain at 48 hpi, except for *ppw-1(tm914)* and *sago-2(tor135),* where *n* = 24 replicate; *sago-2(tor135); ppw-1(tm914); vsra-1(tor193)* and *vsra-1(tor193),* where *n* = 14 replicate. At 72 hpi, *n* = 14 replicates per strain except for *rde-1(ne219)*, where *n* = 22. ns = P[≥[0.05, *0.01[≤[P[<[0.05, **0.001[≤[P[<[0.01, ***P[<[0.001. Horizontal gray box indicates the range values of controls (average ± 2×SD). (**D**) Representative images of wild-type (N2, top) or *rde-1(ne219*, bottom) live animals at 48 (left), 72 (middle) and 96 hpi (right) in absence (C) or presence (+OrV) of OrV. (**E**) Size measurement of wild-type (N2) or *rde-1(ne219*) live animals at 48, 72 and 96 hpi in absence (C) or presence (+OrV) of OrV. Lines represent the mean ± standard deviation. *n* = 17 to 40 replicates per strain, with an average of 26 per strain. (**F**) Average brood size per day of wild-type (N2) or *rde-1(ne219*) animals in absence (C) or presence (+OrV) of OrV. *n* = 20 replicates per strain except for *rde-1(ne219)* +OrV, where *n* = 40. (**G**) Total brood size per replicate of wild-type (N2) or *rde-1(ne219*) animals in absence (C) or presence (+OrV) of OrV. *n* = 20 replicates per strain except for *rde-1(ne219)* +OrV, where *n* = 40. (**H**) Survival probability of wild-type (N2), *rde-1(ne219)*, *ppw-1tm914); sago-2(tor135)*, and *vsra-1(tm1637)* animals in absence (Control) or presence (+OrV) of OrV. *n* = 46 to 86 replicates per strain.

We next asked whether these proteins have functional antiviral roles at 48 and 72 hpi. To test this, we used the mutants mentioned above and also included a *sago-2(tor135); ppw-1(tm914); vsra-1(tor193)* triple mutant in case of potential redundancy and, as a control, the single *vsra-1(tor193)* mutant. Plates were inoculated at hatching and individual animals were examined by RT-qPCR for RNA2 at 48 and 72 hpi. We observed increased viral load in the positive control of *drh-1(tm1329)* (adjusted *P* = 0.0002) (Fig. 7B). *rde-1(ne219)* animals also had a significantly increased viral load (adjusted *P* < 0.0001), indicating that RDE-1 has a continuous antiviral role once the infection is established. The *sago-2(tor135); ppw-1(tm914)* double mutant also displayed increased viral load (adjusted *P* = 0.0058), suggesting that, as seen at early time points, redundancy between *sago-2* and *ppw-1* mask increased viral load in single mutants. This increased viral load was not observed in the *sago-2(tor135); ppw-1(tm914); vsra-1(tor193)* triple mutant (adjusted *P* = 0.0898), suggesting that VSRA-1 is necessary for the antiviral function of SAGO-2 and PPW-1, or that through an unidentified mechanism, *vsra-1(tor193)* could act as a genetic suppressor of *sago-2(tor135)* and *ppw-1(tm914)*. Later on, at 72 hpi, only *rde-1(ne219)* animals had an increased viral load (adjusted *P* < 0.0001) (Fig. 7C), suggesting that only *rde-1* is necessary for viral clearance at late times post inoculation, and that additional levels of redundancy may mask a role for *sago-2(tor135); ppw-1(tm914)*.

### RDE-1 is required for healthy ageing upon infection

OrV infection does not result in loss of fitness phenotypes in wild-type animals, and leads to only a mild reduction in progeny numbers in the sensitive *drh-1(ok3465)* and JU1580 strains^14^. For this reason, it was unexpected to encounter a developmental defect in the inoculated *rde-1(ne219)* animals. This defect manifested as a reduction in body size (Fig. 7DE), and was first apparent at 48 hpi, although the difference in size relative to controls continued to increase until our last sampling time of 96 hpi. At 96 hpi, uninfected control animals were on average 1251 ± 38 µm and infected control animals were on average 1216 ± 49 µm (adjusted *P* = 1.0000). Meanwhile, uninfected *rde-1(ne219)* animals were on average 1190 ± 36 µm and infected *rde-1(ne219)* animals were 699 ± 121 µm (adjusted *P* < 0.0001). Moreover, this was accompanied by a reduction in brood size (Fig. 7FG). The average brood size of uninfected control animals was 247 ± 29, whilst inoculated wild-type animals had an average brood size of 247 ± 46 (adjusted *P =* 0.6704). Meanwhile, uninfected *rde-1(ne219)* animals had an average brood size of 270 ± 27 and inoculated *rde-1(ne219)* had an average brood size of 41 ± 40 (adjusted *P* < 0.0001). In addition, 10 % of the inoculated *rde-1(ne219)* animals displayed sterility, *vs* none in any other condition, and another 10 % had fewer than 5 progeny. Lastly, when we examined the lifespan of wild-type, *rde-1(ne219), sago-2(tor135); ppw-1(tm914)* and *vsra-1(tm1637),* we observed a small, yet significant, difference in lifespan in *rde-1(ne219)* alone. The median survival time of uninfected *rde-1(ne219)* animals was 11 days post infection (95% CI, 10–13), whilst for infected *rde-1(ne219)* animals it was 10 days post infection (95% CI, 8–11) (adjusted *P* = 0.044) (Fig. 7H). Altogether, these results indicate that inability of *rde-1(ne219)* to clear the virus results in a small reduction in lifespan and severe developmental and reproductive defects.

## DISCUSSION

AGO proteins are essential for antiviral defence across animal species. In *C. elegans*, most studies have focused on their role in endogenous small RNA-mediated gene regulation. Here, we used the *C. elegans*–OrV pathosystem to examine the function and dynamic regulation of AGOs upon viral infection. Focusing on RDE-1, SAGO-2, PPW-1 and VSRA-1, we described dynamic localisation patterns and upregulation in bystander cells in early time points, together with absence of AGO-bound vsiRNAs. Later during infection, we observed different localisation patterns, bound visRNAs and RISC-proximal interaction networks. Progression of viral load in different *ago* mutants indicated that these proteins do not induce viral degradation at early stages, but determine the outcome of the infection at later time points, switching the balance between the establishment of latent *vs*. chronic infections and proving essential for health-span.

### AGOs modulate infection outcome

In plants, invertebrates and undifferentiated mammalian cells, AGOs often determine cell and organism survival upon viral infection. In *C. elegans*, few studies have reported phenotypic defects in virally inoculated *ago* mutants. Namely, inoculated *rde-1* mutants have been reported to have increased symptom severity and a modest reduction in lifespan^16,25^. *drh-1* mutants, which abrogate RNAi upstream of RDE-1, and fail to activate a transcriptional antiviral response, have reduced lifespan as well, accompanied by a small but significant reduction in progeny numbers^14,35^. The studies which have analysed lifespan were conducted on individuals that were born on inoculated plates, similarly to our experimental approach, where animals were inoculated upon hatching, and described similar findings. However, the reported pathogen induced lethality has always been modest in scale, with animals perishing well into adulthood. In this study, apart from pathogen induced lethality, we also observed severe growth and developmental defects in inoculated *vs* control *rde-1* mutants. These consisted of a 40% reduction in body size and an 85% reduction in progeny production. In contrast, inoculated *vs* control wild-type animals had a non-significant 2% reduction in body size and no reduction in progeny production. These results indicate that apart from their modest role modulating survival, AGO proteins are essential for health-span upon viral infection.

A link between pathogen load and health has remained elusive in *C. elegans*. This suggests that both resistance, defined as the ability of the host to restrict and clear pathogens, and tolerance, defined as the ability of the host to maintain health while having a neutral impact on pathogen fitness, are robust mechanisms in this host^48^. Resistance is controlled by multiple defence responses, such as RNAi, viral uridylation, and transcriptomic responses^49^. Mutations in key genes of these pathways result in increased viral loads^14,16,36,50^, without reported defects in health, suggesting that robust tolerance mechanisms act independently from resistance mechanisms. Given how uncommon health defects upon infection are, the nature of the tolerance mechanisms employed by *C. elegans* host remains elusive. However, we can speculate that protein quality control, maintenance of intestinal integrity, and lysosomal and autophagy functions, among others, constitute mechanisms involved in tolerance. The severe health defects reported here suggest that either the magnitude of the increased viral load surpasses what has been observed before, and there is a correlation in *C. elegans* between viral load and health, or that RNAi acts as both a resistance and a tolerance mechanism in this system. In the latter case, this could be through endogenous gene regulation, which allows adaptation and tolerance to infection; through direct interactions between AGO proteins and pathways involved in tolerance, as we observed proximal interactions between AGO proteins and multiple tolerance pathways; or due to a combination of both. Additional studies are necessary to provide a conclusive answer.

AGO-mediated regulation of health-span could be directly linked to AGO’s modulation of infection trajectory of the infection. In wild-type animals, the infection is mostly cleared from 48 hpi, when a latency state is entered. Here we report that *rde-1* mutants have high viral loads at 48 hpi, which remain high up to our last sampling time point of 72 hpi. These results indicate a chronic infection is established, characterised by continuous high viral loads, and is in contrast to the latent infection established in wild-type animals, in which there are latent stages of lower viral load between episodic reactivations. These results resemble what has been reported upon acute infection of *Drosophila melanogaster* and *Aedes aegypti*, where RNAi mutants have increased viral loads and perish sooner than wild-type animals, which are able to clear the infection^13,51^. However, RNAi mutants in *D. melanogaster* are ultimately able to clear viral infection as well, yet display this increased mortality, suggesting RNAi, viral load and tolerance are uncoupled in this system^52^. In contrast, the pathogenic effects of infection in *A. aegypti* are primarily controlled by RNAi. Assessing the viral load of *rde-1* mutants throughout the whole lifespan of individual animals would allow us to determine whether resistance and tolerance could be uncoupled in this pathosystem.

### Temporal dynamics of AGO function

Our spatiotemporal analysis of AGO localisation indicated that there was AGO upregulation in bystander cells, with no detectable expression in colonised cells, at 12 hpi. This resembles what has been reported in mammalian systems through single cell RNA-seq (scRNA-seq), where antiviral proteins are often downregulated in colonised cells^29,30^. These data suggest that intracellular dynamics upon infection may be more complex than previously anticipated, and that analysing heterogeneous cell populations, either in whole animals, tissues or plates, may provide limited information. Moreover, scRNA-seq analysis of infected cells has indicated that responses of cells with different amounts of virus, which could be due to intercellular differences in response or due to different times of exposure within a tissue, vary greatly, suggesting that heterogeneity within infected cells could also mask important insights^53^. In our analysis, we have observed that AGO proteins behave very differently in early and late infection time points, with AGO expression in bystander cells early on, and expression in colonised cells at later time points. These results suggest OrV could contain an active mechanism of VSR. Its closely related virus, flock house virus (FHV), was one of the first animal viruses in which an active VSR was characterised^54,55^. In FHV, the B2 protein binds dsRNA and inhibits cleavage by Dicer. This would limit the vsiRNA pool, and given that unloaded AGOs can be degraded if unloaded^56^, this could lead to reduced AGO levels. However, no B2 homolog has been described in OrV, and our results indicate that AGO proteins bind endogenous and vsiRNAs at the same time, suggesting a more active inhibitory mechanism at play. Alternatively, AGO translation inhibition could be due to 5’ cap dependent translation inhibition in infected cells, where translation through internal ribosome entry sites or through alternative complexes would allow for the continued translation of viral proteins. This has been observed in several RNA viruses, such as poliovirus, which suppresses host cap-dependent translation via cleavage of translation initiation factors by viral proteases while maintaining translation of viral proteins through their internal ribosome entry sites^57^, and vesicular stomatitis and influenza viruses, which drive translation of viral RNAs with short 5’ UTRs using alternative initiation factors^58^. AGOs could be affected by and directly regulate this process, as our RISC-proximal interactome identified several proteins which are involved in 5’ cap recognition and 5’ cap translation initiation. Furthermore, our temporal analysis revealed that AGO expression was only restricted to bystander cells transiently, with AGO expression in colonised cells at later time points. More work would be necessary to elucidate the mechanism responsible for the reduced AGO levels observed in infected cells during early infection.

Concordant with the undetectable AGO expression in infected cells, we did not observe enrichment in the AGO-bound vsiRNAs at 12 hpi. This was despite high numbers of vsiRNAs in the total RNA samples. Moreover, the small proportion of secondary vsiRNAs at 12 hpi *vs* 24 hpi suggests that vsiRNAs are actively being produced at 12 hpi. In previous studies, we observed decreased viral load from 14 hpi onwards, suggesting that the vsiRNA pathway may be at a threshold of producing enough secondary vsiRNAs at the sampling time of 12 hpi to degrade the virus and that vsiRNA may be responsible for the decrease in viral load that takes place from 14 hpi onward. However, another contributing factor for the decrease in viral load observed from 14 hpi and onwards could be egress, which we have previously observed from 14 hpi^22^. It is also likely that both possibilities contribute to the decrease in viral load that happens soon after our sampling time, and that OrV has evolved to ward off RNAi until the first release of new virions starts taking place. At 24 hpi we observed AGO-bound vsiRNAs, specifically associated with the primary AGO RDE-1 and secondary AGO SAGO-2. Whilst these two proteins have been previously been reported to be involved in antiviral RNAi^14–16^, direct loading had not been reported before. As expected, RDE-1 was bound to primary vsiRNAs, and some secondary vsiRNAs and SAGO-2 to secondary vsiRNAs alone. For both proteins, the majority of bound sRNAs were endogenous sRNAs, suggesting that they retain endogenous sRNA regulation functions alongside their antiviral functions. Moreover, SAGO-2 was only bound to vsiRNAs complementary to RNA1, concordant with the *sago-2* mutant not having an increased viral load at this time point (24 hpi), and most endogenous siRNAs bound to SAGO-2 targeted innate immunity genes. In contrast, RDE-1 was bound to both RNA1 and RNA2 and *rde-1* mutants had increased viral load.

Inoculation at different developmental times influences the progression of the infection, with inoculation of recently hatched L1 animals resulting in two viral load peaks and establishment of latency at later time points, and inoculation of older L4 larvae resulting in a delayed increase in viral load and no reduction within our sampling time^22,23,31^. Different inoculation protocols, and use of stocks with differing concentrations, similarly affected infectivity and load in *sago-2* mutants: (1) inoculation of bleached and starved animals with a non-saturating stock that resulted in OrV detection in ∼ 40% of wild-type animals resulted in an increased number of infected animals in *sago-2* mutants^15^, (2) inoculating adults and screening a mixed-aged progeny with a viral stock of unknown infectivity resulted in increased load in *sago-2* mutants^14^, and (3) inoculation of recently hatched L1 animals with a saturating stock resulted in a small increase in load at 10 hpi^22^. These results indicate SAGO-2 has antiviral functions, and combined with our more in-depth analysis, in which we only observed increased load when *sago-2* mutants were combined with *ppw-1* mutant at 48 hpi, suggest that SAGO-2 modulates viral load early on through regulation of endogenous targets, and that upon inoculation with a saturating viral stock – which could be analogous to the use of a high MOI in cell culture – SAGO-2’s antiviral function is not enough to limit viral replication.

The central role for RDE-1 in the antiviral RNAi response has been reported before^14,16^ and was recapitulated with our experimental conditions. The differences in viral load and health-span between *rde-1* and *sago-2* mutants suggest either that RDE-1 has independent roles or that there is redundancy within secondary AGOs. In agreement with the redundancy between secondary AGOs, we reported increased load in a *sago-2;ppw-1* double mutant and a multiple AGO mutant has been reported to be more sensitive to OrV than the single *sago-2* mutant^14^. Furthermore, we observed a significant fraction of 22G vsiRNAs in RDE-1 complexes. Endogenous 22G siRNAs have been observed to be bound to RDE-1 before, albeit at a smaller magnitude^15^. This could be related to the relative abundance of primary and secondary siRNAs in the samples. In our samples, secondary vsiRNAs were much more abundant than primary siRNAs. Importantly, bound 22G vsiRNAs could explain the central role RDE-1 has upon viral infection. RDE-1’s independent roles could be through the regulation of endogenous targets. A recent study has reported that RDE-1 regulates ER-associated stress, which acts together with ERAD to preserve ER homeostasis and function upon viral infection^44^. Through this pathway, RDE-1 could be regulating both resistance and tolerance.

To conclude, in this study we have revealed dynamic and multifaceted roles for AGOs during OrV infection. We have shown that AGO activity is highly regulated throughout infection, and as a consequence they do not modulate early infection, but become critical as infection progresses, shaping its long-term outcome.

## MATERIALS AND METHODS

### *C. elegans* strain maintenance

All *C. elegans* strains used in this study are derived from the N2 Bristol strain unless specified and are listed in Table S3. Strains were maintained and experiments were performed at 20 °C on nematode growth medium (NGM) plates seeded with *Escherichia coli* OP50 bacteria under standard conditions^59^.

To achieve synchronized animal populations, plates containing eggs were rinsed with M9 buffer to eliminate larvae and adult animals while retaining the eggs. After a 1-hour interval, plates were subjected to another M9 buffer wash to gather the larvae that had hatched during that period.

### OrV stock preparation, quantification, and inoculation

JU2624 animals from one freshly starved plate were inoculated with OrV by soaking in viral stock of strain JUv1580_vlc (GeneBank PP738529.1, PP738530.1) for 1 hour. The volume was then divided among 50 9-cm NGM plates and allowed to grow for 5 days until starved. Animals were then resuspended in 25 ml of M9 (0.22 M KH2PO4, 0.42 M Na2HPO4, 0.85 M NaCl, and 1 mM MgSO4), let stand for 15 min at room temperature, vortexed, and centrifuged for 2 min at 400g. The supernatant was centrifuged twice at 21,000g for 5 min and then passed through a 0.2-μm filter.

RNA of the resulting viral stock was serially diluted in M9 and used to inoculate recently hatched ERT54 animals. After 24 h, the percentage of animals expressing the marker for each dilution was quantified, and the least concentrated dilution that resulted in ∼ 95 % of marker activation was selected for use in subsequent experiments. Synchronized populations were inoculated with the concentrated stock by pipetting the viral stock on top of the bacterial lawn containing the animals.

For the standard curve, viral RNA was extracted using QIAamp Viral RNA Mini Kit (Qiagen). cDNA of OrV was obtained using Superscript IV Reverse Transcriptase (Invitrogen) and a reverse primer at the 3′ end of RNA2. Approximately 1000 bp of the 3′ end of RNA2 was amplified using a forward primer containing 20 bp coding the T7 promoter and Phusion High-Fidelity DNA Polymerase (NEB). The PCR product was gel purified using Monarch DNA Gel Extraction Kit (NEB) and an *in vitro* transcription was performed using T7 polymerase (NEB). The remaining DNA was then degraded using TURBO DNAse (Thermo Fisher Scientific). RNA concentration was determined by NanoDrop (Thermo Fisher Scientific), and the number of molecules per microliter was determined using the online tool EndMemo RNA Copy Number Calculator (www.endmemo.com/bio/dnacopynum.php). Primers used can be found in Table S3.

### Live imaging and image analysis

Animals were mounted on 2% agarose pads on slides and immobilized with 20 mM NaN_3_. The anterior part of the intestine was imaged using Leica DMi8 TCS SP8 confocal microscope with a 63×/1.40 HC PL APO CS2 oil objective. For quantifications, the same imaging conditions were used within experiments. All stacks along the z-axis were obtained at 0.2985 µm intervals, and all images were analysed and processed using ImageJ(FIJI)^60,61^.

Images presented correspond to maximum projections of 2 to 4 contiguous slices. Plot profiles were generated using a 10-pt wide straight line going from the cytoplasm into the lumen. Intensity values were manually aligned at their peak apical values and averaged to obtain the single value that is displayed. Puncta quantifications were done blindly on control and infected images, quantifying all intestinal puncta that was distinct from autofluorescence that was captured within one image. Images of wild-type animals were used to determine autofluorescence. Nuclear intensity was determined by measuring the fluorescence intensity of region of interests encircling the intestinal nuclei.

Animal size was determined by drawing a segmented line across the whole length of the animal. A one-way ANOVA was performed to compare conditions as all groups showed no significant deviation from normality. This was followed by Tukey’s HSD post hoc test for pairwise comparisons.

### CRISPR editing

The mCherry::HA::*sago-2* knock-in, the *vsra-1(tor193*) deletion and the TurboID promoter swap were generated by homology directed repair of CRISPR-Cas9–induced DNA double-strand breaks and selected using pRF4::*rol-6(su1006)*^62^.

The mCh::HA::*sago-2* knock-in was generated in an N2 background. The insertion was generated using Cas9 protein, a tracrRNA-crRNA duplex and a dsDNA repair template. The 5′ end of *sago-2* was targeted.

The *vsra-1(tor193*) deletion was generated in both an N2 and *sago-2(tor135); ppw-1(tm914)* background. The deletions were generated using Cas9 protein, two tracrRNA-crRNA duplexes and a ssODN repair template. The 5′ and 3′ ends of the *vsra-1* open-reading frame were targeted.

The TurboID promoter swap was generated in strain DAM1284 using Cas9 protein, two tracrRNA-crRNA duplexes and a dsDNA repair template. The 5′ and 3′ of *pie-1* promoter were targeted.

The injection mixes contained 30 pmol Streptococcus pyogenes Cas9 (IDT), 90 pmol tracrRNA (IDT), 47.5 pmol of each crRNA, 500 ng dsDNA or 0.11 µg/μL ssODN, 25 ng/μL of pRF4::*rol-6(su1006)* plasmid, and nuclease-free water to bring the final volume to 20 μL. Young adult hermaphrodites were injected in the germline. For selection of edited genomes, injected animals were transferred to individual culture plates, incubated for 3 to 4 days at 20 °C, and 16 F1 animals (wild type or Rol) from two plates containing high numbers of Rol animals were selected and transferred to individual NGM plates. After laying eggs, F1 animals were lysed and genotyped by PCR using two primers flanking the editing site. Sanger sequencing was used to determine the precise molecular lesion (TAGC, SickKids). The genomic sequences that were targeted for editing, and the primers used can be found in Table S3.

The YFP::RDE-1 knock-in was introduced in mosSCI site ttTi5605^63^ in an *rde-12(tm3644); rde-8(tm2252)* background using plasmid based delivery of Cas9 and sgRNA^64^. For this purpose, 5’ gatatcagtctgtttcgtaa was cloned into pDD122. A self-excising drug selection cassette was used for selection^65^. YFP::RDE-1 was backcrossed into an N2 background.

The DRH-1::mKate2 extrachromosomal array was generated by amplifying *drh-1* from cDNA. The injection mix contained 20ng/uL pRF4::*rol-6(su1006)*; 100ng/uL salmon sperm DNA; and 20ng/uL DRH-1::mKate2 plasmid. Positive animals were screened by rol phenotype and mKate2 fluorescence. *vbaSi62[peft-3::yfp::rde-1 locus ttTi5605]II; rde-12(tm3644)* animals were used for injections. The *rde-12(tm3644)* allele was outcrossed after generation of the stable line.

### FISH

The FISH protocol was adapted from previous studies^22,66^. Inoculated and control animals were washed with PBS–0.05% Tween (PBST) and centrifuged for 2 min at 1350 rpm four times, discarding the supernatants. One ml of 4% paraformaldehyde in PBST was added to each tube, and samples were incubated at room temperature for 15 min. Samples were then washed three times with PBST and permeabilised in 70% ethanol in PBST at 4 °C overnight. The following day, samples washed three times with PBST and twice with Sodium Saline Citrate (150 mM NaCl, 15 mM Na_3_C_6_H_5_O_7_). Samples were then incubated for 3 min with wash buffer A (1 ml of Stellaris RNA FISH wash buffer A, 0.5 ml of deionized formamide, and 3.5 ml of H_2_O).

Forty probes against OrV were designed using Oligostan^67^, 22 against RNA1, and 18 against RNA2. The sequences of the probes can be found in Table S3. The probes were annealed as follows: 2 μL of 0.83 μM probe sets, 1 μl of 50 μM fluorescent labeled amplification product (FLAP) label, 1 μl of NEB3, and 6 μl of H_2_O were incubated at 85 °C for 3 min, 65 °C for 3 min, and 25 °C for 5 min. The FLAP labels contained CAL Fluor 610 or Quasar 670 modifications at both the 5′ and 3′ ends of the following sequence: 5′-AATGCATGTCGACGAGGTCCGAGTGT (Biosearch Technologies).

One μL of annealed probe solution was then mixed with 99 μL of hybridization buffer (90 μL of Stellaris smiFISH hybridization buffer and 10 μL of deionized formamide). 100 μL of hybridization buffer containing the smiFISH probes were then added to each sample, and the samples were incubated overnight at 37 °C in a rotary shaker. The following day, samples were added 1 mL of wash buffer A2 (400 µL of Stellaris RNA FISH wash buffer A and 1.6 mL of H_2_O), incubated for 30 min in at 37 °C, and then incubated for 30 min in wash buffer A2 containing 0.1 ng of 4′,6-diamidino-2-phenylindole (DAPI) at 37 °C. Samples were then incubated 5 min in Stellaris RNA FISH wash buffer B, centrifuged, washed once with PBST. Samples were mounted using Vectashield (Vector Labs) mounting medium. Samples were imaged using Leica DMi8 TCS SP8 confocal microscope using a 63×/1.40 HC PL APO CS2 oil objective. Images were analyzed and processed using ImageJ (Fiji)^60,61^. Plot profiles were generated using a 10-pt wide straight line going across the full length of an infected cell.

### Single worm lysis and RT-qPCR

For single worm lysis, inoculated and control animals were washed with PBS–0.05% Tween (PBST) and centrifuged for 2 min at 1350 rpm three times. Animals were then transferred to a 20 µL of PBST and individually picked with an eyelash or pipetted into 1 µL of lysis buffer (5 mM 1M Tris-HCl pH 8, 0.5 % Triton X-100, 0.5 % Tween 20, 0.25 mM EDTA, 1 mg/mL Proteinase K). Tubes were incubated at 65 °C for 10 min and 85 °C for 1 min. Samples were diluted to 25 µL prior to use, and 2.5 µL were used per RT-qPCR reaction. RT-qPCRs were performed using Power SYBR Green RNA-to-CT 1-Step (Applied Biosystems) on a QuantStudio 3 Real-Time PCR System (Thermo Fisher Scientific). A standard curve was used for OrV quantifications (details above). Primers used for RT-qPCRs can be found in Table S3. A one-way ANOVA followed by Dunnett’s multiple-comparison test, using a linear model on log10-transformed viral loads, was used to determine statistical significance between mutant strains and the control.

### Protein lysate

Synchronous control and inoculated populations of animals were harvested at 12 or 24 hpi in PBST, washed three times with PBST and once with ddH2O. Approximately 80 µL of worm pellets were used per replicate. The worm pellets were flash frozen in a dry ice/ethanol bath and stored at –80 °C.

The frozen worm pellets for immunoprecipitation for RNA-seq were then resuspended 1:1 (v/v) in ice-cold EDTA Complete buffer (30 mM HEPES, 100 mM potassium acetate, 10% glycerol, 10 mM EDTA, 0.1% NP-40, 2 nM Dithiothreitol, 1:100 Phosphatase Inhibitor Cocktail 2 (Sigma-Aldrich), 1:100 Phosphatase Inhibitor Cocktail 3 (Sigma-Aldrich), 2 tablets of cOmplete Mini EDTA-free Protease Inhibitor Cocktail (Roche) per 5 ml, 1:100 SUPERaseIn RNase Inhibitor) and homogenized by sonication (Bioruptor Pico) for 10 cycles of 30 s ON/30 s OFF. Lysates were centrifuged at 13 500 × g for 15 min at 4 °C, and the supernatant was transferred to a fresh tube. A Lowry Assay (Bio-Rad) was used to determine the total protein concentration using a NanoDrop 1800C spectrophotometer (Thermo Fisher).

The frozen worm pellets for streptavidin pulldowns for TurboID were then resuspended 1:1 (v/v) in ice-cold modified RIPA buffer (50 mM Tris-HCl, 150 mM NaCl, 0.1 % SDS, 0.5 % sodium deoxycholate, 1 % Triton X-100, 1 mM EDTA, 2 mM DTT, 2 tablets of cOmplete Mini EDTA-free Protease Inhibitor Cocktail (Roche) per 5 ml, 1:100 Phosphatase Inhibitor Cocktail 2 (Sigma-Aldrich), 1:100 Phosphatase Inhibitor Cocktail 3 (Sigma-Aldrich) and homogenized by sonication (Bioruptor Pico) for 10 cycles of 30 s ON/30 s OFF. Lysates were treated with 250 units/mL of TurboNuclease for 15 min at 4 °C. TurboNuclease was inactivated by increasing the SDS concentration of the samples to 0.4 % and incubating for 10 min at 4 °C. Lysates were centrifuged at 13500g for 15 min at 4 °C, and the supernatant was transferred to a fresh tube. A Lowry Assay (Bio-Rad) was used to determine the total protein concentration using a NanoDrop 1800C spectrophotometer (Thermo Fisher).

### Immunoprecipitation

For each IP replicate, 2 × 50 µg of lysate was set aside before immunoprecipitation. Of the remaining lysate 1-1.5 mg total protein lysate was incubated with 20 µL of Unconjugated Magnetic Agarose beads (ChromoTek) equilibrated in EDTA Complete buffer at 4 °C for one hour. After pre-clearing, the supernatant was transferred to a tube containing 20 µL of GFP-Trap Magnetic Agarose beads (ChromoTek) equilibrated in EDTA Complete buffer and incubated at 4 °C for one hour. Beads were washed 3 × 10 min with EDTA Complete buffer and finally resuspended in EDTA Complete buffer. 10 % of the remaining volume was set aside. Four volumes of TRI Reagent were added to the remaining IP product and to 1 × 50µg of lysate that was set aside before. Samples were flash frozen in a dry ice/ethanol bath and stored at –80 °C. 1 × 50 µg of lysate and 10% remaining volume post-IP that were set aside were denatured with 4× Bolt Buffer and 1× reducing agent, incubated at 70 °C for 10 min and stored at – 80 °C prior to blotting.

### RNA extraction

Lysate and IP samples were thawed by vortexing the tubes at room temperature for 15 min. 10% of 1-bromo-3-chloropropane was added to each tube, the tubes were inverted, and centrifuged at 12,000g for 15 min at 4 °C. One volume of phenol:chloroform:isoamyl:alcohol (25:14:1, pH 4.5) was added to the aqueous phase and centrifuged at 12,000g for 15 min at 4 °C. The aqueous phase was transferred to a new tube to which 20 µg glycogen, 0.3 M sodium acetate (pH 5.2) and 1 volume isopropyl alcohol were added. Samples were incubated at – 20 °C for 30 min and then centrifuged at 16,000g for 30 min at 4 °C. The supernatant was discarded and 900 µL of 70 % ice-cold ethanol were added. Samples were incubated at RT for 10 min and then centrifuged at 16,000g for 10 min at 4 °C. The supernatant was discarded and 900 µL of 70 % ice-cold ethanol were added. Samples were incubated at RT for 5 min and then centrifuged at 16,000 g for 10 min at 4 °C. The pellet was allowed to air dry before resuspending it in 11 µL of nuclease-free H_2_O and Qubit quantification.

### RNA 5**’** Polyphosphatase treatment

Each sample was then incubated with 10× reaction buffer, 10 U of RNA 5′ polyphosphatase and 20 U of SUPERaseIn for 30 min at 37 °C. Samples were then added 150 µL of phenol:chloroform:isoamyl alcohol (25:24:1) and centrifuged at 16,000 g for 5 min at RT. The aqueous layer was then added 20 µg of glycogen, 15 µL 3 M sodium acetate (pH 5.2) and 660 µL of ethanol, incubated at – 20 °C for 30 min and centrifuged at 16,000 g for 30 min at 4 °C. The pellet was then washed with 900 µL of 70 % ice-cold ethanol twice and air dried.

### Library preparation

One µg of total RNA and the maximum amount of IP RNA from each sample was used for sRNA library preparation. The NEBNext® Low-bias Small RNA Library Prep Kit (NEB) was used, according to the manufacturer’s protocol. The PCR product was visualized using 10% PAGE stained with SYBRGold (Life Technologies) and a region of 140–160 bp was excised. DNA was eluted overnight at room temperature in elution buffer (3.3 M NaCl, 100 mM Tris pH 7.5, 1 mM EDTA), and precipitated with 20 μg glycogen and 1× volume isopropanol overnight at –20 °C. The resulting DNA was resuspended in 20 μL Ultrapure™ water, and quantified using a Qubit HS DNA kit (ThermoFisher). All samples were pooled in equal amounts into a 10 nM solution and sequenced as 100 bp single end reads on an Illumina NovaSeq X.

### sRNA read processing, alignment and feature counting

Small RNA reads from IP and input libraries were processed with the Nextflow pipeline sRNAseq-nf (github.com/imu93/sRNAseq-nf; [release/commit]^68^). Adapter sequences (3′ AGATCGGAAGAG 5′) were removed with Cutadapt v5.2^69^, discarding reads without adapter and reads with more then 5% ambiguous bases, and trimmed reads were length-selected to [18-27] nt with pullseq v1.0.2. Read quality was assessed with FastQC v0.12.1 and MultiQC v1.32^70^.

Reads were aligned to the *C. elegans* genome ([WormBase release WBP19]) using Bowtie v1.3.1^71^, allowing a single mismatch (-v 1) and reporting all best-stratum alignments (-a —best — strata). Reads aligning to more than one locus were assigned to a single position with the unique-weighted mapping (UWM) strategy implemented in siRmap, which places each multi-mapping read probabilistically among its candidate loci, weighting each locus by abundance of uniquely mapping reads on the same strand within a 250-nt window. Resolved alignments were expanded to one record per sequenced read.

Resolved alignments were assigned to genomic features with featureCounts (Rsubread v2.20.0^72,73^) using the annotation file caenorhabditis_elegans.PRJNA13758.WBP19.overlapping_annotation.gff3 (WormBase release WBP19). In this annotation each genomic position is assigned to a single non-overlapping feature, and sense (S) and antisense (As) features are represented separately, enabling unambiguous assignment of multi-mapping reads. Counting was strand-specific, required at least 80% of a read to overlap with a features, and assigned each read to the feature with the largest overlap. This produced a feature-by-library count matrix for each of the infected and control sample sets.

### Identification and visualization of AGO-enriched sRNA targets

All downstream analyses were performed in R (4.2.1) using the tidyverse^74^. Raw counts were normalized to counts per million (CPM) by dividing each library by its total assigned read count in millions, and a pseudocount of 0.01 was added to every CPM value after normalization so that the fold-changes remain defined when input counts are zero.

Enrichment was assessed separately for each AGO (SAGO-2, VSRA-1, PPW-1, RDE-1), time point (12 h and 24 h) and condition (control and infected). Each AGO IP had three biological replicates. Input libraries were not AGO-specific: four input replicates were sequenced for each time point and condition and shared by all AGOs. Each IP replicate was therefore compared with the mean input CPM of the four input replicates from the same time point and condition. A feature was called enriched in an AGO IP if, in each of the three IP replicates independently, (1) the IP CPM was at least 5 and (2) the IP/input CPM fold-change was at least 2. Both criteria had to be met in every replicate. Feature identifiers were parsed into biotype and strand.

For each AGO, time point and condition, MA plots were drawn with M as the mean log2(IP/input) across IP replicates and A as the mean of [log2(IP CPM) + log2(input CPM)]/2 across replicates, with enriched features highlighted. Plots were generated with ggplot2 and ggh4x^75,76^. The FEA was performed in R using clusterProfiler^77^ and the org.Ce.eg.db annotation^78^, testing Biological Process, Molecular Function, and Cellular Component ontologies against a background of all GO-annotated *C. elegans* genes. Terms with Benjamini-Hochberg-adjusted *P* < 0.05 were considered significantly enriched.

### Fluozin3

Animals were placed in plates containing 3 µM of Fluozin3 at the time of hatching. Thirty min before imaging, animals were transferred to regular NGM plates.

### TurboID affinity purification

Pre-clearing of 1 mg of lysate was performed using agarose beads (ThermoFisher) and rotated at 4 °C for 1 h. Samples were then centrifuged at 500 g for 1 min at 4 °C and the supernatant was transferred to a fresh tube where it was combined with 10 µL 50 % v/v streptavidin-conjugated sepharose beads (Sigma) triple-washed with RIPA buffer and rotated at 4 °C for 1 hr. Following centrifugation at 500 x g for 1 min at 4 °C, the supernatant was transferred to a fresh tube and stored for downstream analysis while beads were processed for mass spectrometry analysis.

### Mass spectrometry preparation

Sepharose beads were washed at 4 °C for 10 min × 7 times using DROSO buffer (30 mM HEPES, 100 mM potassium acetate, 2mM magnesium acetate). Samples were then submitted to the Network Biology Collaborative Centre (NBCC) at the Lunenfeld-Tanenbaum Research Institute where they underwent on-bead trypsin digestion.

### timsTOF Pro 2 acquisition

Half of the digested peptides were acquired on a Bruker timsTOF Pro 2 in data-dependent acquisition (DDA) mode. Digested peptides were loaded onto Evotip Pure per manufacturer instructions and eluted from the Performance column (8 cm × 150 µm with 1.5 µm beads) at 40 °C with 60SPD pre-formed acetonitrile gradient generated by Evosep One system. The Evosep One was coupled to the timsTOF Pro 2 using a 20 µm diameter emitter tip (Bruker). The column toaster was set to 40 °C. The overall length of the DDA method was 22 minutes. The MS1 scan had a mass range of 100-1700 Da in PASEF® mode, within the mobility range (1/K0) of 0.85 to 1.3 V·s/cm2. Monovalent cations were excluded from fragmentation using a polygonal filter. Both accumulation and ramp time were set to 100 ms (with 4 PASEF ramps and active exclusion at 0.4 min). The target ion intensity was set to 17,500 with intensity threshold at 1750. The cycle time was 0.53 seconds.

### Data search and analysis

timsTOF Pro 2 data was stored, searched, and analyzed using ProHits laboratory information management system (LIMS) platform. Files were searched with MSFragger v.4.1 within the ProHits LIMS. The spectra were searched with the *C. elegans* Uniprot proteome, UP000001940, with no isoforms, and OrV protein sequences (GenBank: XAO36419.1, XAO36421.1, XAO36422.1, and XAO36420.1). Acetylated protein N-term and oxidated methionine were set as variable modifications. Precursor mass tolerance was set to 20 ppm on either side. Fragment mass tolerance was set to 20 ppm. Enzymatic cleavage was set to trypsin with 2 missed cleavages. MSBooster and Percolator were turned on. Percolator required a minimum probability of 0.5 and did not remove redundant peptides. The target-decoy competition method was used to assign q-values and PEPs. For ProteinProphet, the maximum peptide mass difference was set to 30 ppm. When generating the final report, the protein FDR filter was set to 0.01. FDR was estimated by using both filtered PSM and protein lists. Razor peptides were used for protein FDR scoring. All other parameters were default.

To determine high-confidence proximal protein interactors, samples were analyzed separately with SAINTexpress v.3.6.3^79^. Proteins needed at least two unique peptides to be included in the SAINTexpress analysis. For each analysis, N2 and DAM samples were used as negative controls. Controls were compressed to n = 10 with no bait compression^79–82^. Unique preys or those with 1.5× greater average spectra vs nanobody control (JMC425) with a Bayesian FDR (BFDR) ≤ 0.05 (scored against N2) were identified as significant hits. Protein interaction maps (dot plots) were created with custom R scripts, available at GitHub (https://github.com/jmclaycomb/TurboID_AGOs). Manual curation and assignment of proteins to various groups was performed, using information from various sources, including Wormbase and the Alliance of Genome Resources, the STRING database, UniProt, and g:Profiler^83–87^. For generation of the STRING networks, confidence was set at 0.7 and experimental confidence was set at 0.7. The FEA was performed as described above.

### Brood size

Animals were synchronized as described above, and +OrV plates were inoculated at the time of hatching as described above. Upon reaching L4 stage, 20-40 individuals of each genotype and condition were placed on NGM plates, with 1 worm/plate. Every 24 h the adult was transferred to a fresh plate, and the number of larvae was scored the following day. This continued until the adult hermaphrodite was no longer laying eggs. The total number of larvae that hatched by a single hermaphrodite over the course of the egg-laying period, as well as the average number of larvae laid by day, were determined. Normality of total brood size was assessed separately for each strain using the Shapiro–Wilk test in R, using the stats package. As the data deviated significantly from normality, differences in total brood size between strains were assessed using the Kruskal–Wallis test, followed by pairwise Wilcoxon rank-sum tests with Benjamini–Hochberg correction for multiple comparisons, both analyses performed with the stats package.

### Lifespan

Animals were synchronized as described above. Eight plates per genotype and condition, with 15 animals per plate, were set up. + OrV plates were inoculated at the time of hatching as described above. Each plate was scored for alive, dead (immobile and unresponsive to touch) or excluded (bagging or escaped the plate) animals each day, until no remaining alive animals were left. During the egg-laying period, all animals were moved to a fresh plate every day. A Kaplan–Meier survival analysis was performed in R using the ggsurvplot from the package survminer. Differences between survival curves were assessed using the log-rank test, as implemented in the ggsurvplot function.

## ACKNOWLEDGEMENTS

We thank members of the Claycomb’s and Elena’s labs for fruitful discussions and to the lab of Dr. Tomas Hurd for the use of their confocal microscope. We thank Cassandra Wong of the Network Biology Collaborative Centre Proteomics Facility (RRID: SCR_025375) at the Lunenfeld-Tanenbaum Research Institute for BioID mass spectrometry analysis. The facility is supported by the Canada Foundation for Innovation and the Ontario Government. Some strains were provided by the CGC, which is funded by NIH Office of Research Infrastructure Programs (P40 OD010440). V.G.C. was supported by grant MSCA 2024-PF-01-101207897 funded by Horizon Europe Marie Sklodowska-Curie Actions (https://rea.ec.europa.eu/funding-and-grants/horizon-europe-marie-sklodowska-curie-actions_en).

## AUTHOR CONTRIBUTIONS

V.G.C: Conceptualization, Data Curation, Formal Analysis, Funding Acquisition, Investigation, Methodology, Project Administration, Supervision, Validation, Visualization, Writing – Original Draft Preparation, Writing – Review & Editing. I.M-U: Data Curation, Formal Analysis, Software, Visualization. M.S.R: Formal Analysis, Investigation, Software. G.M: Investigation. A.B: Resources. S.F.E: Supervision, Writing – Review & Editing. J.M.C: Conceptualization, Funding Acquisition, Methodology, Project Administration, Resources, Supervision, Writing – Review & Editing.

**Supplementary Figure 1. AGO expression over time.** (**A**) Differential expression profile of the *C. elegans* AGO over time upon inoculation upon hatching. Data from Castiglioni et al (2024). (**B**) Localization of GFP tagged RDE-1, SAGO-2, PPW-1 and VSRA-1 in the intestine in absence (Control) or presence (+OrV) of OrV at 8 hpi in live animals. Images are maximum intensity projections. (**C**) Localization of GFP tagged RDE-1, SAGO-2, PPW-1 and VSRA-1 in the intestine in presence (+OrV) of OrV at 12 hpi in live animals. Images are maximum intensity projections.

**Supplementary Figure 2. AGO colocalization at 12 hpi.** (**A**) Colocalization of mCherry tagged SAGO-2 and GFP tagged RDE-1 (top left), PPW-1 (top right) and VSRA-1 (bottom left) in the intestine in absence (Control) or presence (+OrV) of OrV at 12 hpi in live animals. Images are maximum intensity projections.

**Supplementary Figure 3. vsiRNAs along OrV genome associated to the input and each IP.** (**A**) Distribution of viral sRNAs belonging to RNA1 and RNA2 present at 12 hpi and 24 hpi in input (purple, top left) and IPs of RDE-1 (pink, top right), SAGO-2 (yellow, middle left), PPW-1 (light blue, middle right) and VSRA-1 (green, bottom left) along the viral genome.

**Supplementary Figure 4. vsiRNAs size distribution of input and each IP.** (**A**) 5’ nucleotide and length distribution of aligned vsiRNAs present in total libraries and IPs of RDE-1, SAGO-2, PPW-1 and VSRA-1 at 12 hpi. The average of biological replicates is shown, with four replicates for total libraries and three for each AGO.

**Supplementary Figure 5. Posterior upregulation of GFP::PPW-1 at 24 hpi.** (**A**) Localization of GFP tagged PPW-1 in the intestine in presence (+OrV) of OrV at 24 hpi in live animals. Images are maximum intensity projections. (**B**) Quantification of fluorescence intensity of GFP::PPW-1 in the anterior (top) and posterior (bottom) intestine of control and infected animals. Lines represent the mean and shaded areas represent the standard error. *n* = 10 to 13 replicates per strain and condition.

**Supplementary Figure 6. Colocalization of SAGO-2 with different intestinal markers.** (**A**) Colocalization of GFP tagged SAGO-2 (top) and CemOrange2::RAB-5 (middle) in the intestine in absence (Control) or presence (+OrV) of OrV at 24 hpi in live animals. Merge in bottom image. Images are maximum intensity projections. (**B**) Colocalization of GFP tagged SAGO-2 (top) and CemOrange2::LGG-1 (middle) in the intestine in absence (Control) or presence (+OrV) of OrV at 24 hpi in live animals. Merge in bottom image. Images are maximum intensity projections. (**C**) Colocalization of GFP tagged SAGO-2 (top) and SQST-1::CemOrange2 (middle) in the intestine in absence (Control) or presence (+OrV) of OrV at 24 hpi in live animals. Merge in bottom image. Images are maximum intensity projections. (**D**) Colocalization of GFP tagged SAGO-2 (top) and SCPL-4::mScarlet (middle) in the intestine in absence (Control) or presence (+OrV) of OrV at 24 hpi in live animals. Merge in bottom image. Images are maximum intensity projections.

**Supplementary Figure 7. AGO localization at 24 hpi.** (**A**) Localization of GFP tagged CSR-1, SAGO-1, NRDE-3, ALG-1, RRF-1, RRF-3, WAGO-10, mKate tagged ALG-2 and N2 animals in the intestine in absence (Control) or presence (+OrV) of OrV at 24 hpi in live animals. Images are maximum intensity projections. (**B**) Quantification of puncta and fluorescence intensity of GFP tagged CSR-1, SAGO-1, NRDE-3, ALG-1 and mKate tagged ALG-2 in control and infected animals. For puncta, error bars represent the standard deviation. For line graphs, lines represent the mean and shaded areas represent the standard error. *n* = 8 to 17 replicates per strain and condition.

**Supplementary Figure 8. AGO colocalization at 24 hpi.** (**A**) Colocalization of mCherry tagged SAGO-2 and GFP tagged RDE-1 (top left), PPW-1 (top right) and VSRA-1 (bottom left) in the intestine in absence (Control) or presence (+OrV) of OrV at 24 hpi in live animals. Images are maximum intensity projections.

**Supplementary Figure 9. AGO proximal interactors upon infection.** (**A-D**) Cytoscape map of all RDE-1 (A), SAGO-2 (B), PPW-1 (C) and VSRA-1 (D) +OrV TurboID data. The average spectral counts of each bait are represented via colour shift from light to dark and the BFDR by solid (less than or equal to 0.01) or dashed (between 0.02 and 0.05) lines.

**Supplementary Figure 10. AGO proximal interactors in control samples.** (**A-D**) Cytoscape map of all SAGO-2 (A), PPW-1 (B), VSRA-1 (C) and RDE-1 (D) control TurboID data. The average spectral counts of each bait are represented via colour shift from light to dark and the Bayesian False Discovery Rate (BFDR) by solid (less than or equal to 0.01) or dashed (between 0.02 and 0.05) lines. (**E**) Proximal interactors of more than one AGO +OrV. Light grey indicates interaction with two AGO, dark grey indicates interaction with three AGO. The BFDR is indicated by solid (less than or equal to 0.01) or dashed (between 0.02 and 0.05) lines. (**F**) Functional enrichment of proximal interactors of AGO control TurboID data, manually curated to reduce redundancy of overlapping enrichments. Biological process (BP, top), cellular compartment (CC, middle) and molecular function (MF, bottom). Full list is found in supplemental Table S1.

