## Supplementary figures and images for "*C. elegans* Argonautes are dynamic and modulate the trajectory of Orsay virus infection"

### Supplementary figures.pdf

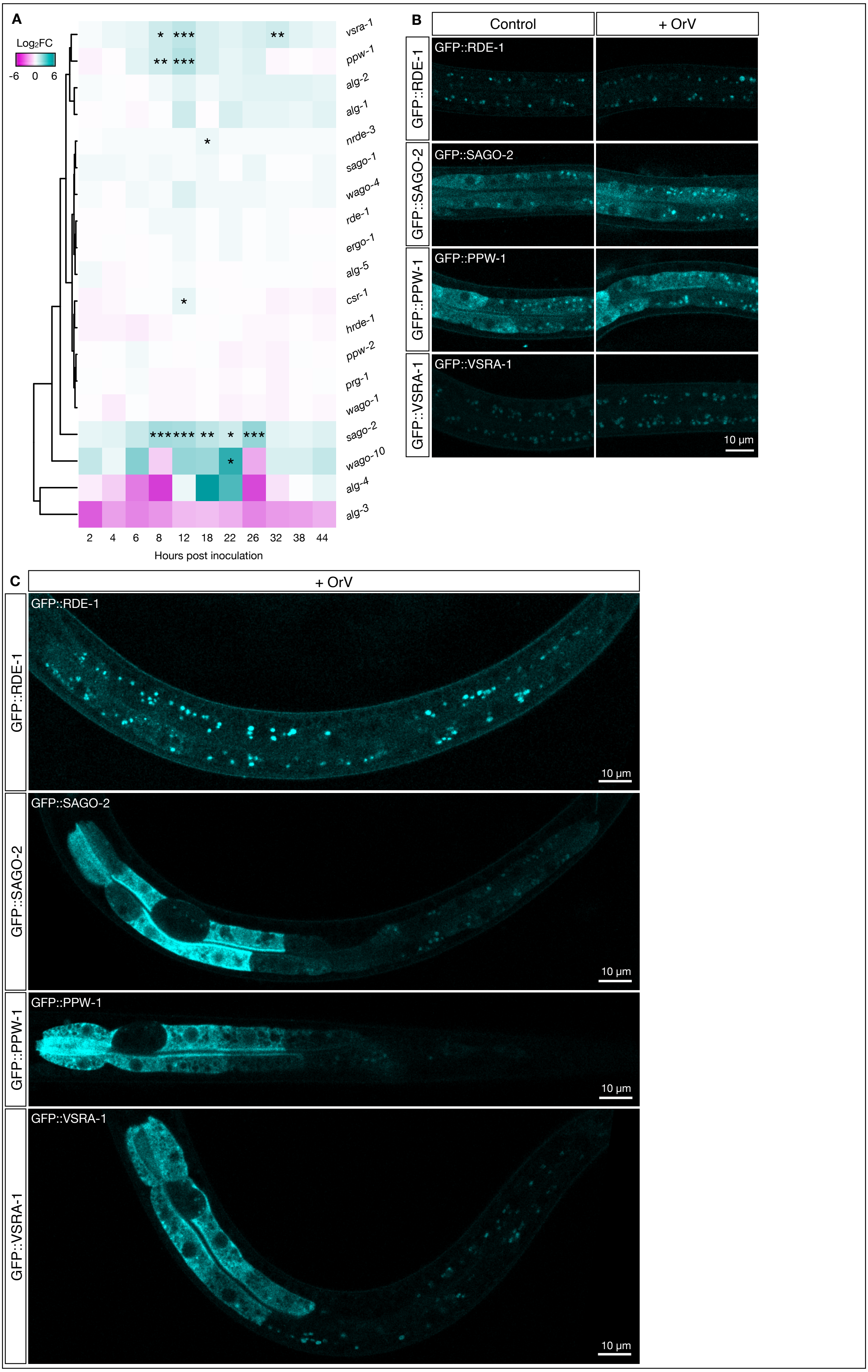

A
Log$_2$FC
-6 0 6
vsra-1 * *** **
ppw-1 ** ***
alg-2
alg-1
nrde-3 *
sago-1
wago-4
rde-1
ergo-1
alg-5
csr-1 *
hrde-1
ppw-2
prg-1
wago-1
sago-2 *** *** ** * ***
wago-10 *
alg-4
alg-3
2 4 6 8 12 18 22 26 32 38 44
Hours post inoculation
B
Control
+ OrV
GFP::RDE-1
GFP::RDE-1
GFP::SAGO-2
GFP::SAGO-2
GFP::PPW-1
GFP::PPW-1
GFP::VSRA-1
GFP::VSRA-1
10 µm
C
+ OrV
GFP::RDE-1
GFP::RDE-1
10 µm
GFP::SAGO-2
GFP::SAGO-2
10 µm
GFP::PPW-1
GFP::PPW-1
10 µm
GFP::VSRA-1
GFP::VSRA-1
10 µm

**A**

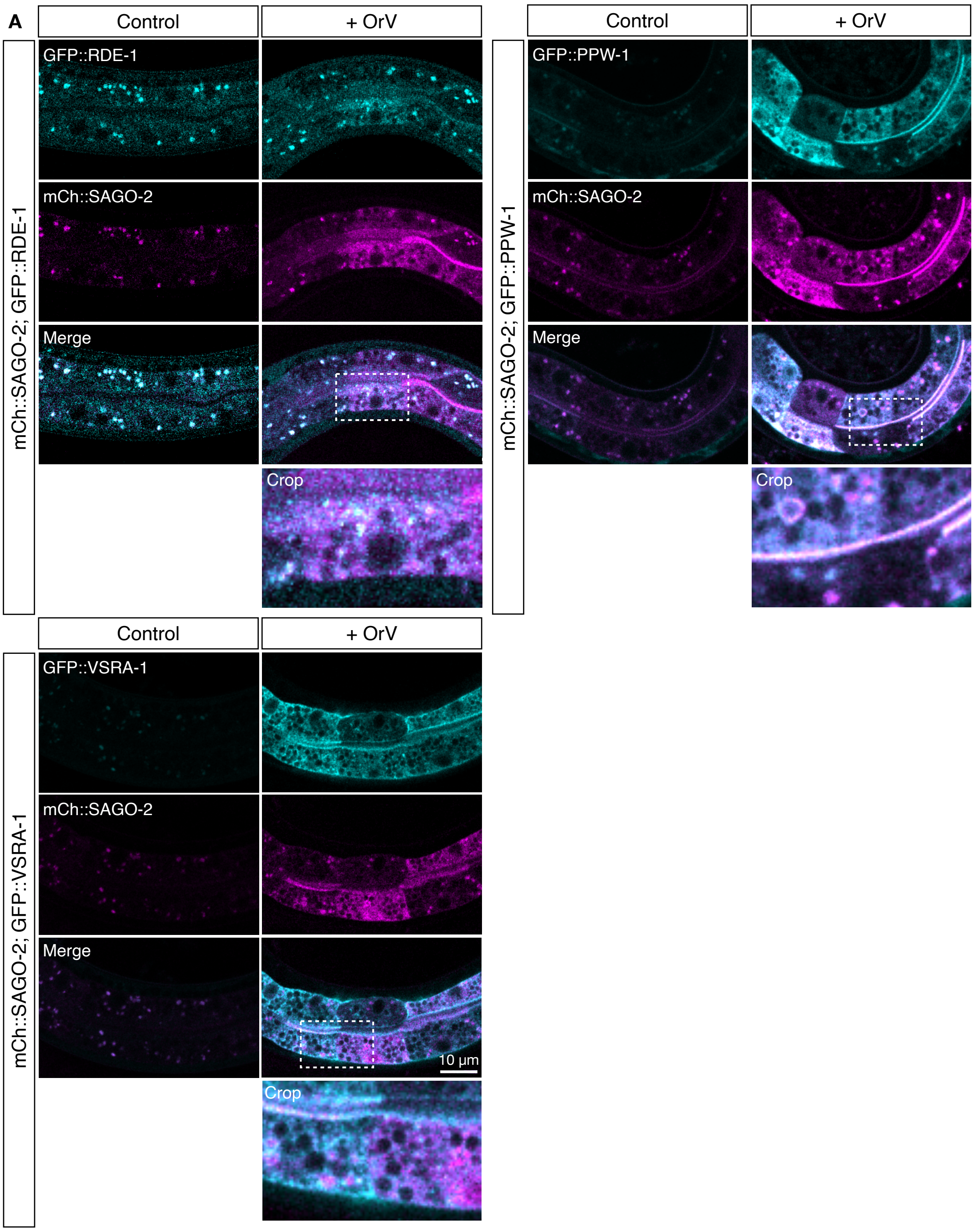


mCh::SAGO-2; GFP::RDE-1
Control
+ OrV
GFP::RDE-1
mCh::SAGO-2
Merge
Crop
mCh::SAGO-2; GFP::PPW-1
Control
+ OrV
GFP::PPW-1
mCh::SAGO-2
Merge
Crop
mCh::SAGO-2; GFP::VSRA-1
Control
+ OrV
GFP::VSRA-1
mCh::SAGO-2
Merge
10 µm
Crop

**A**

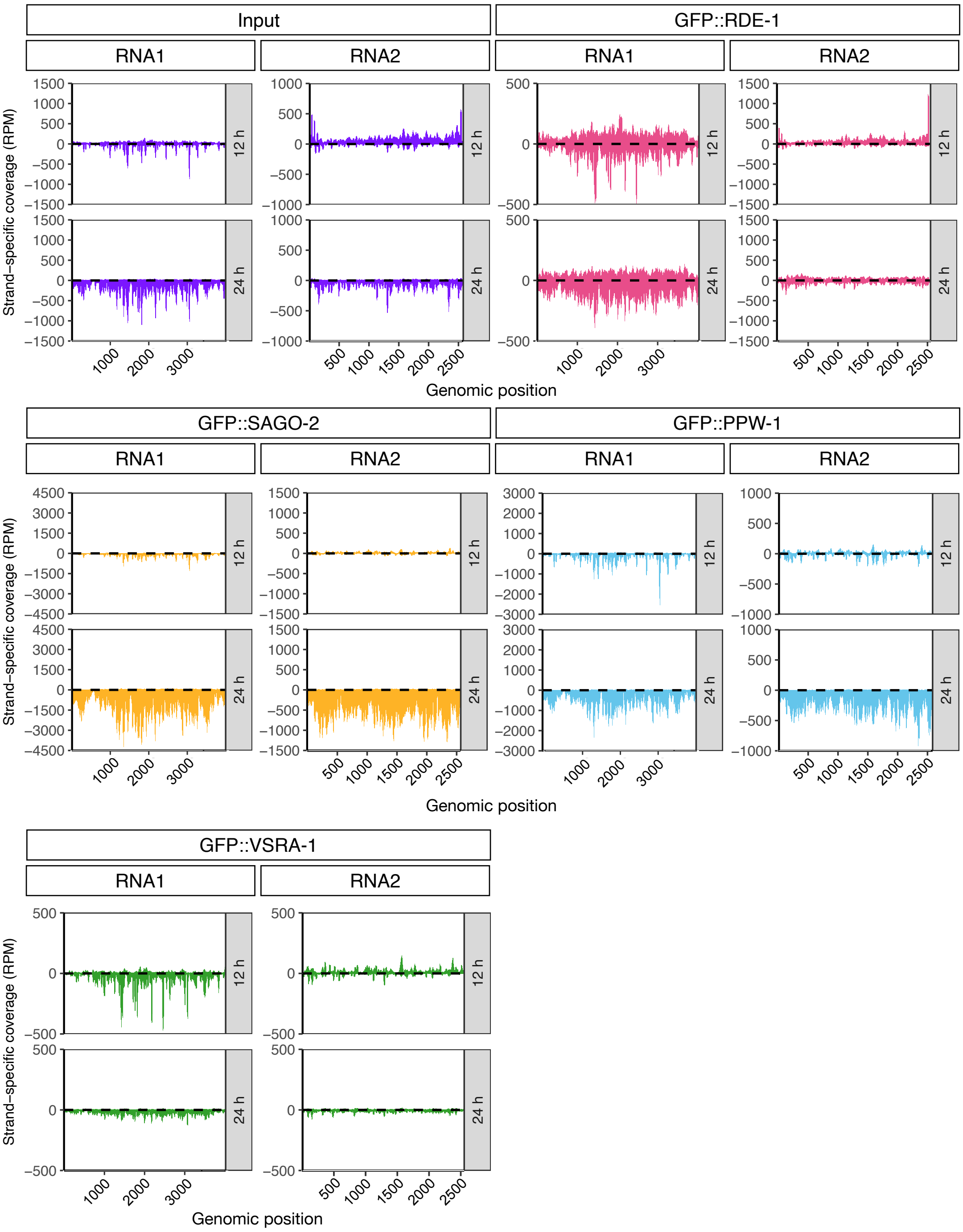

Input
RNA1
RNA2
GFP::RDE-1
RNA1
RNA2
Strand–specific coverage (RPM)
1500 1000 500 0 −500 −1000 −1500
12 h
1000 500 0 −500 −1000
12 h
500 0 −500
12 h
1500 1000 500 0 −500 −1000 −1500
12 h
1500 1000 500 0 −500 −1000 −1500
24 h
1000 500 0 −500 −1000
24 h
500 0 −500
24 h
1500 1000 500 0 −500 −1000 −1500
24 h
1000 2000 3000
500 1000 1500 2000 2500
1000 2000 3000
500 1000 1500 2000 2500
Genomic position
GFP::SAGO-2
RNA1
RNA2
GFP::PPW-1
RNA1
RNA2
Strand–specific coverage (RPM)
4500 3000 1500 0 −1500 −3000 −4500
12 h
1500 1000 500 0 −500 −1000 −1500
12 h
3000 2000 1000 0 −1000 −2000 −3000
12 h
1000 500 0 −500 −1000
12 h
4500 3000 1500 0 −1500 −3000 −4500
24 h
1500 1000 500 0 −500 −1000 −1500
24 h
3000 2000 1000 0 −1000 −2000 −3000
24 h
1000 500 0 −500 −1000
24 h
1000 2000 3000
500 1000 1500 2000 2500
1000 2000 3000
500 1000 1500 2000 2500
Genomic position
GFP::VSRA-1
RNA1
RNA2
Strand–specific coverage (RPM)
500 0 −500
12 h
500 0 −500
12 h
500 0 −500
24 h
500 0 −500
24 h
1000 2000 3000
500 1000 1500 2000 2500
Genomic position

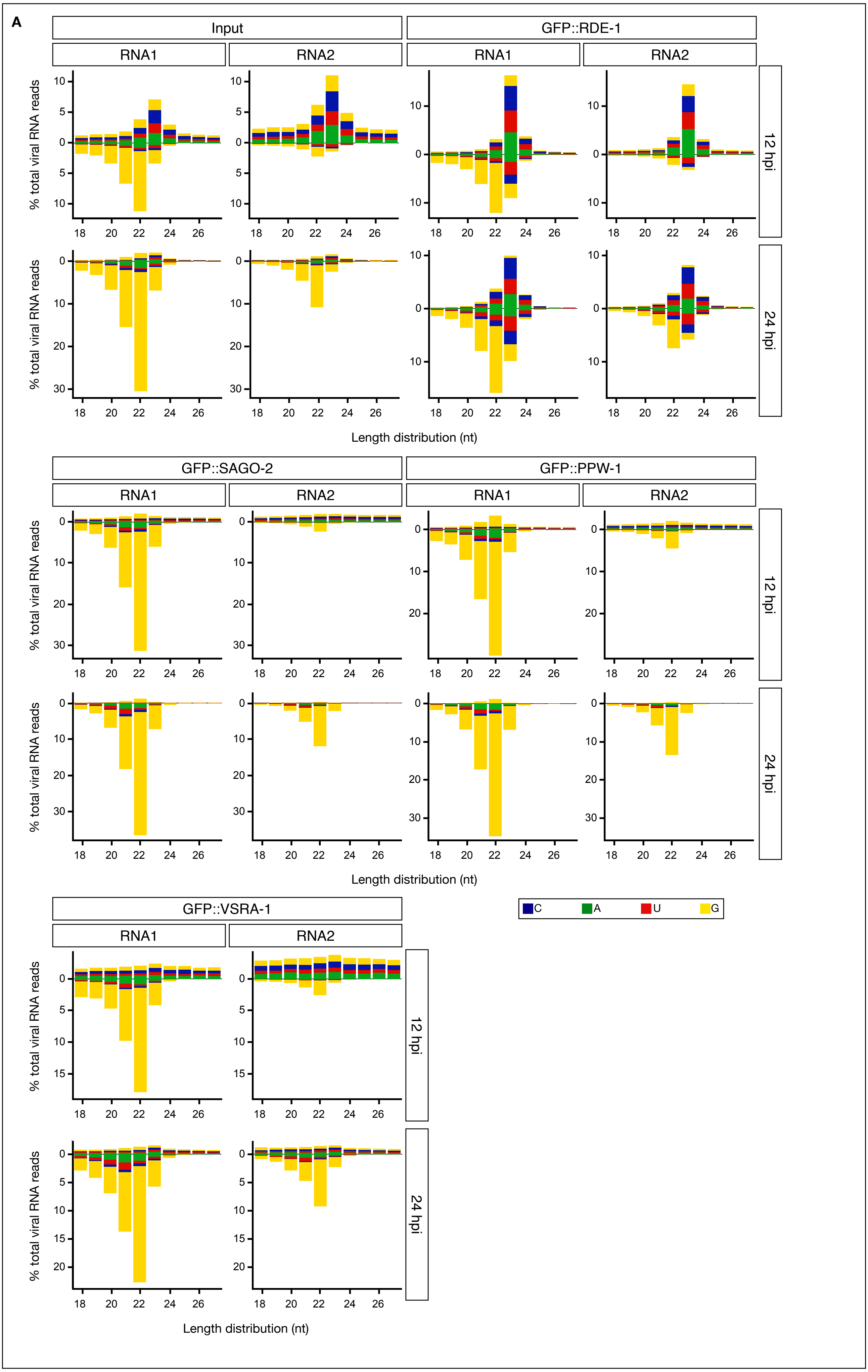

A
Input
RNA1
RNA2
GFP::RDE-1
RNA1
RNA2
12 hpi
24 hpi
% total viral RNA reads
10 5 0 5 10
10 5 0 5 10
10 0 10
10 0 10
18 20 22 24 26
18 20 22 24 26
18 20 22 24 26
18 20 22 24 26
% total viral RNA reads
0 10 20 30
0 10 20 30
10 0 10
10 0 10
18 20 22 24 26
18 20 22 24 26
18 20 22 24 26
18 20 22 24 26
Length distribution (nt)
GFP::SAGO-2
RNA1
RNA2
GFP::PPW-1
RNA1
RNA2
12 hpi
24 hpi
% total viral RNA reads
0 10 20 30
0 10 20 30
0 10 20
0 10 20
18 20 22 24 26
18 20 22 24 26
18 20 22 24 26
18 20 22 24 26
% total viral RNA reads
0 10 20 30
0 10 20 30
0 10 20 30
0 10 20 30
18 20 22 24 26
18 20 22 24 26
18 20 22 24 26
18 20 22 24 26
Length distribution (nt)
GFP::VSRA-1
RNA1
RNA2
12 hpi
24 hpi
C A U G
% total viral RNA reads
0 5 10 15
0 5 10 15
18 20 22 24 26
18 20 22 24 26
% total viral RNA reads
0 5 10 15 20
0 5 10 15 20
18 20 22 24 26
18 20 22 24 26
Length distribution (nt)

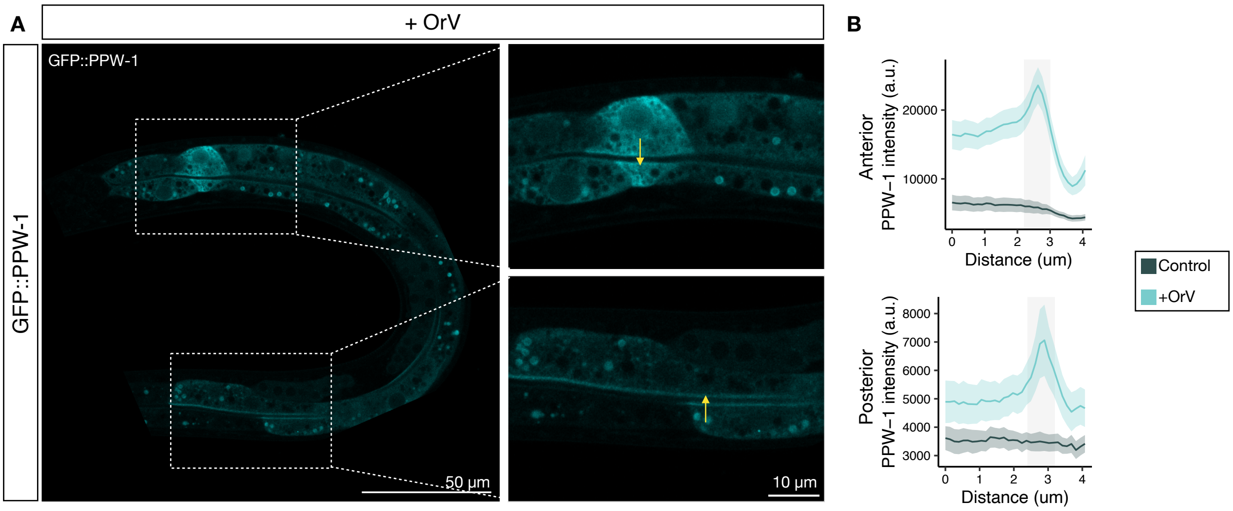

A
+ OrV
GFP::PPW-1
GFP::PPW-1
50 µm
10 µm
B
Anterior
PPW−1 intensity (a.u.)
20000
10000
0 1 2 3 4
Distance (um)
Posterior
PPW−1 intensity (a.u.)
8000
7000
6000
5000
4000
3000
0 1 2 3 4
Distance (um)
Control
+OrV

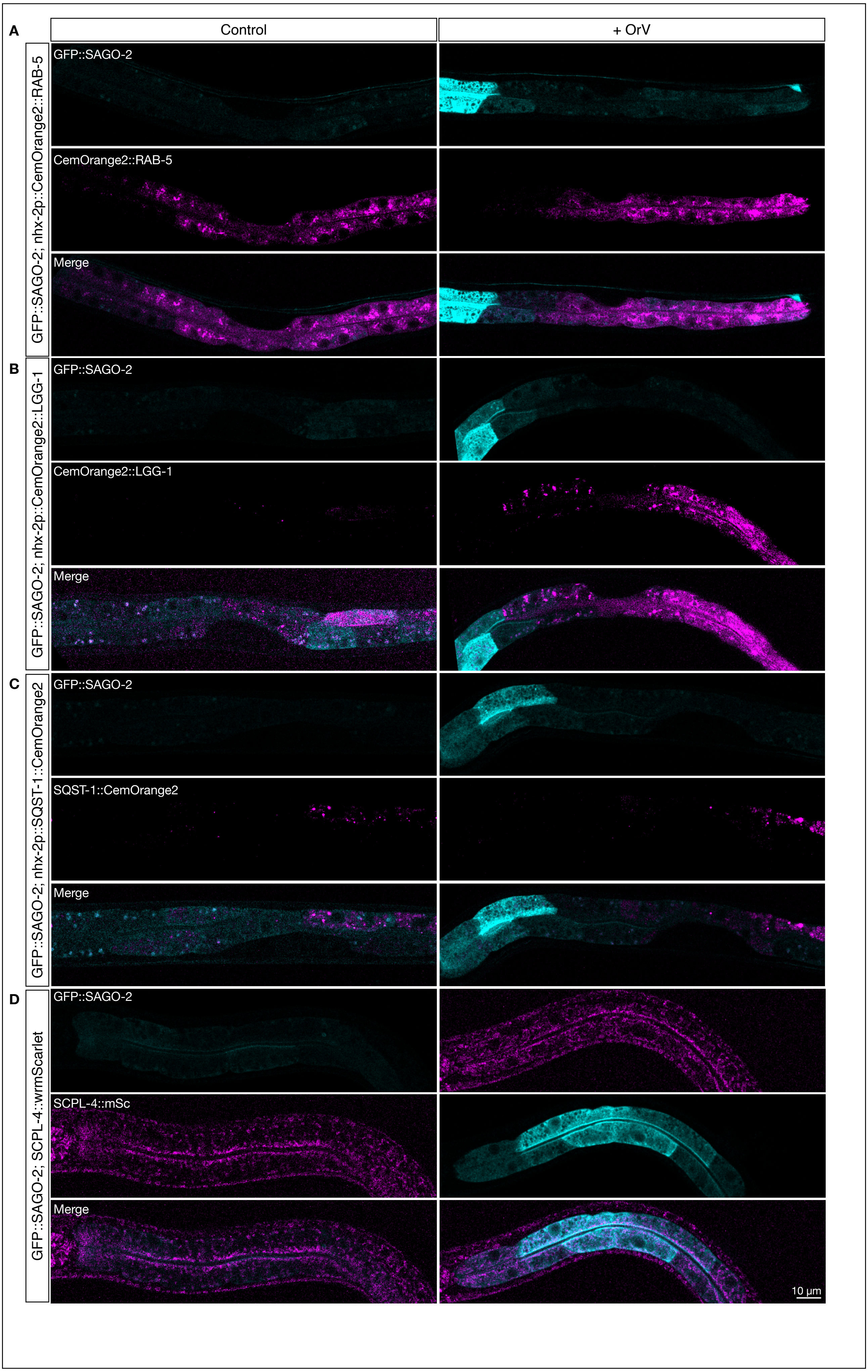

A
Control
+ OrV
GFP::SAGO-2; nhx-2p::CemOrange2::RAB-5
GFP::SAGO-2
CemOrange2::RAB-5
Merge
B
GFP::SAGO-2; nhx-2p::CemOrange2::LGG-1
GFP::SAGO-2
CemOrange2::LGG-1
Merge
C
GFP::SAGO-2; nhx-2p::SQST-1::CemOrange2
GFP::SAGO-2
SQST-1::CemOrange2
Merge
D
GFP::SAGO-2; SCPL-4::wrmScarlet
GFP::SAGO-2
SCPL-4::mSc
Merge
10 µm

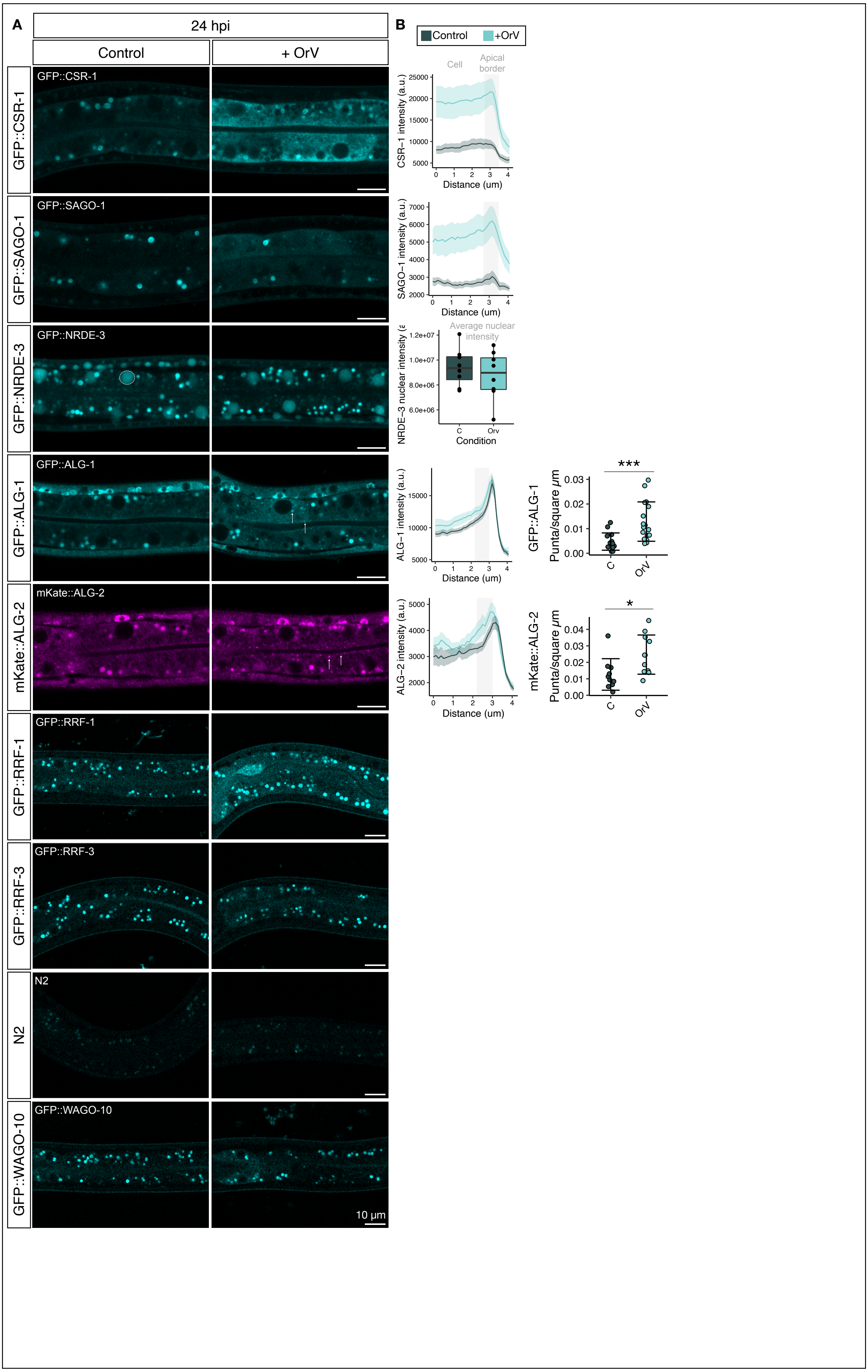

A
24 hpi
Control
+ OrV
GFP::CSR-1
GFP::CSR-1
GFP::SAGO-1
GFP::SAGO-1
GFP::NRDE-3
GFP::NRDE-3
GFP::ALG-1
GFP::ALG-1
mKate::ALG-2
mKate::ALG-2
GFP::RRF-1
GFP::RRF-1
GFP::RRF-3
GFP::RRF-3
N2
N2
GFP::WAGO-10
GFP::WAGO-10
10 µm
B
Control
+OrV
Cell
Apical border
CSR−1 intensity (a.u.)
25000
20000
15000
10000
5000
0 1 2 3 4
Distance (um)
SAGO−1 intensity (a.u.)
7000
6000
5000
4000
3000
2000
0 1 2 3 4
Distance (um)
NRDE−3 nuclear intensity (a
Average nuclear intensity
1.2e+07
1.0e+07
8.0e+06
6.0e+06
C
Orv
Condition
ALG−1 intensity (a.u.)
15000
10000
5000
0 1 2 3 4
Distance (um)
GFP::ALG-1
Punta/square µm
***
0.03
0.02
0.01
0.00
C
OrV
ALG−2 intensity (a.u.)
5000
4000
3000
2000
0 1 2 3 4
Distance (um)
mKate::ALG-2
Punta/square µm
*
0.04
0.03
0.02
0.01
0.00
C
OrV

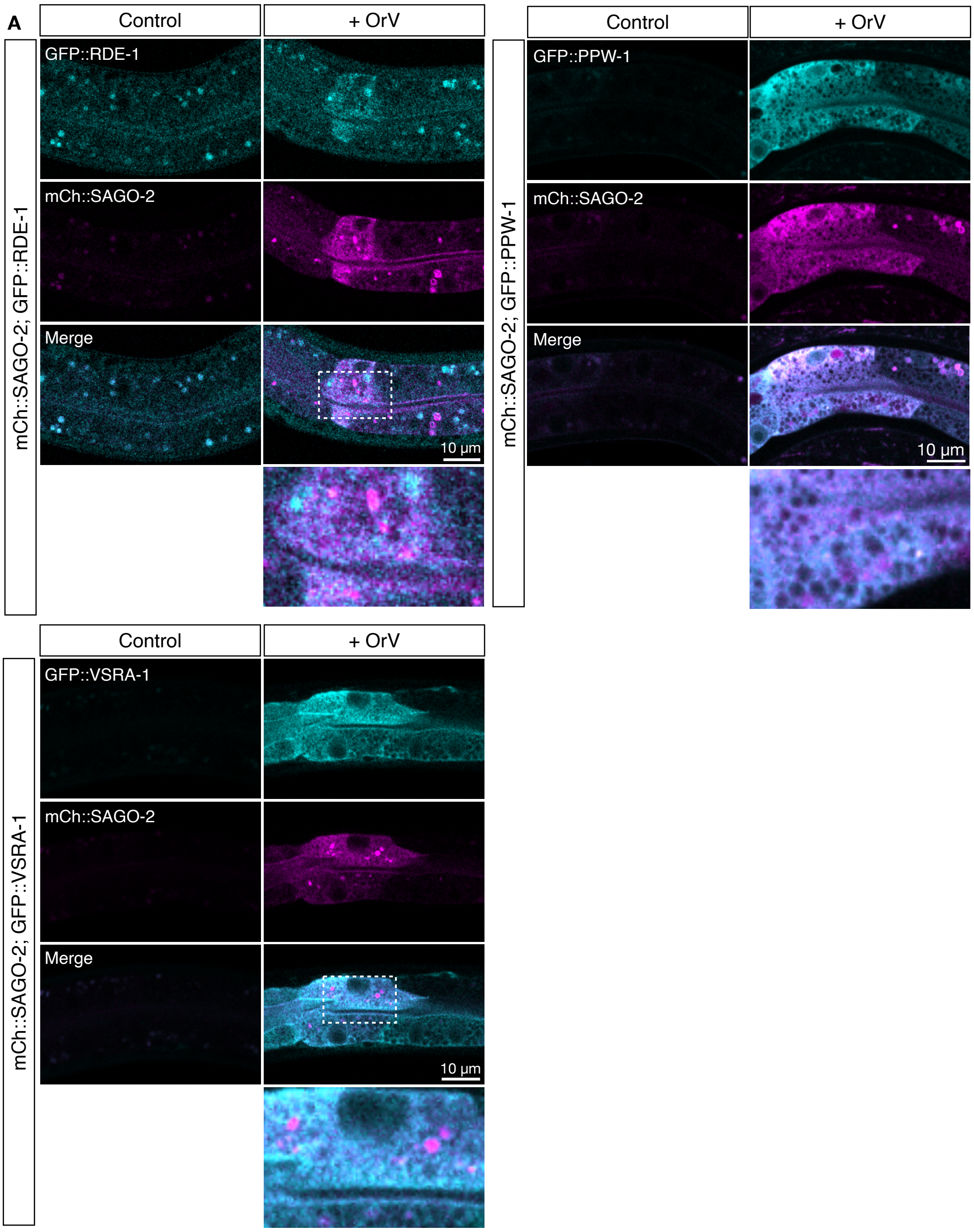


A
Control
+ OrV
mCh::SAGO-2; GFP::RDE-1
GFP::RDE-1
mCh::SAGO-2
Merge
10 µm
Control
+ OrV
mCh::SAGO-2; GFP::PPW-1
GFP::PPW-1
mCh::SAGO-2
Merge
10 µm
Control
+ OrV
mCh::SAGO-2; GFP::VSRA-1
GFP::VSRA-1
mCh::SAGO-2
Merge
10 µm

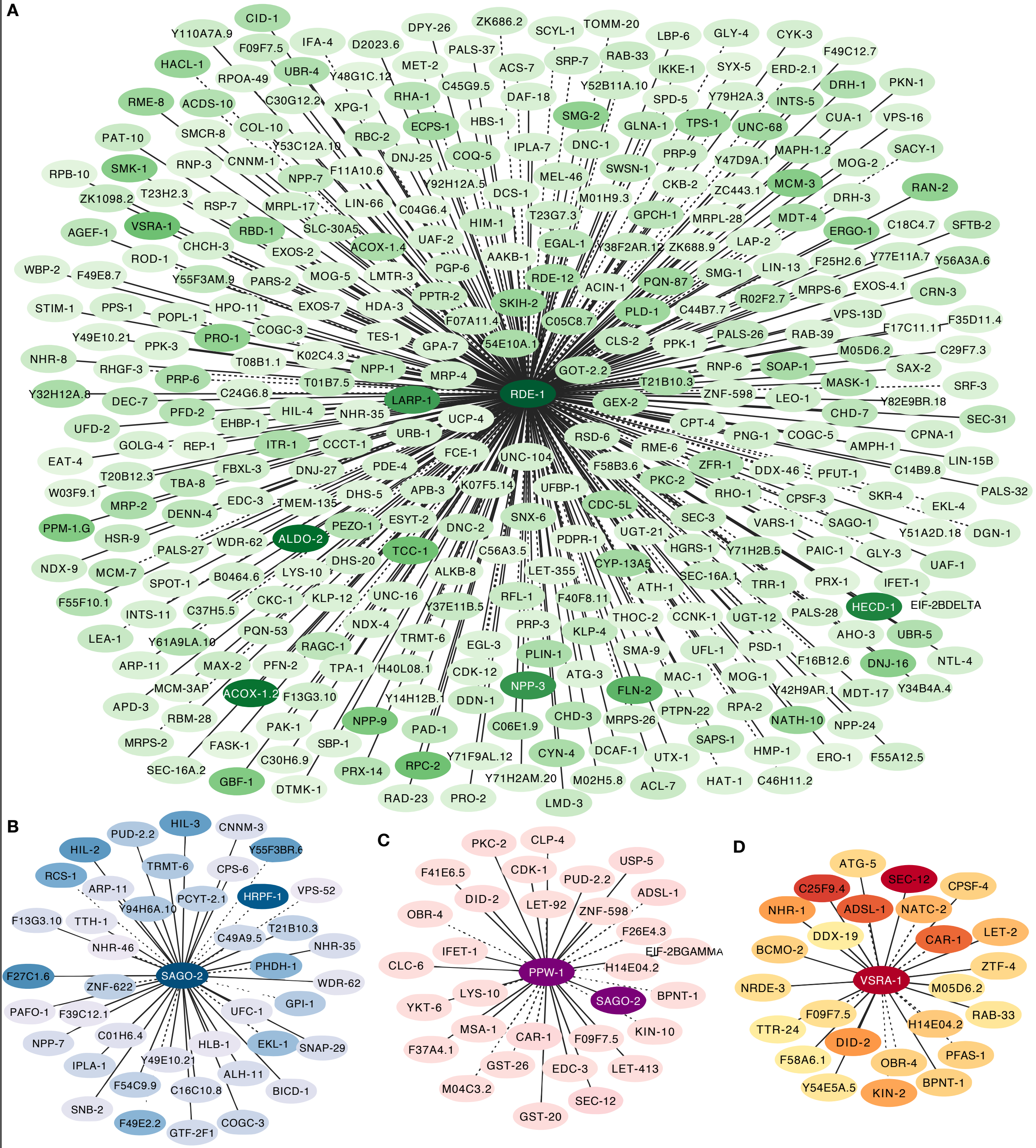

A
CID-1
Y110A7A.9
F09F7.5
IFA-4
D2023.6
DPY-26
ZK686.2
SCYL-1
TOMM-20
LBP-6
GLY-4
CYK-3
F49C12.7
HACL-1
RPOA-49
UBR-4
Y48G1C.12
MET-2
PALS-37
ACS-7
SRP-7
RAB-33
IKKE-1
SYX-5
ERD-2.1
DRH-1
PKN-1
RME-8
ACDS-10
C30G12.2
XPG-1
RHA-1
C45G9.5
DAF-18
Y52B11A.10
SPD-5
Y79H2A.3
INTS-5
CUA-1
VPS-16
PAT-10
SMCR-8
COL-10
Y53C12A.10
RBC-2
ECPS-1
HBS-1
SMG-2
GLNA-1
TPS-1
UNC-68
MAPH-1.2
SACY-1
RPB-10
SMK-1
RNP-3
CNNM-1
NPP-7
F11A10.6
DNJ-25
COQ-5
IPLA-7
DNC-1
SWSN-1
PRP-9
Y47D9A.1
MOG-2
ZK1098.2
T23H2.3
RSP-7
MRPL-17
LIN-66
Y92H12A.5
DCS-1
MEL-46
CKB-2
ZC443.1
MCM-3
DRH-3
RAN-2
AGEF-1
VSRA-1
RBD-1
SLC-30A5
C04G6.4
HIM-1
T23G7.3
M01H9.3
GPCH-1
MRPL-28
MDT-4
ERGO-1
C18C4.7
SFTB-2
ROD-1
CHCH-3
EXOS-2
ACOX-1.4
UAF-2
AAKB-1
EGAL-1
Y38F2AR.12
ZK688.9
LAP-2
F25H2.6
Y77E11A.7
Y56A3A.6
WBP-2
F49E8.7
Y55F3AM.9
PARS-2
MOG-5
LMTR-3
PGP-6
RDE-12
ACIN-1
PQN-87
SMG-1
LIN-13
MRPS-6
EXOS-4.1
CRN-3
STIM-1
PPS-1
POPL-1
HPO-11
EXOS-7
HDA-3
PPTR-2
SKIH-2
C05C8.7
PLD-1
C44B7.7
R02F2.7
VPS-13D
F17C11.11
F35D11.4
Y49E10.21
PPK-3
PRO-1
COGC-3
TES-1
F07A11.4
GPA-7
Y54E10A.1
CLS-2
PPK-1
PALS-26
RAB-39
M05D6.2
C29F7.3
NHR-8
RHGF-3
PRP-6
T08B1.1
K02C4.3
NPP-1
MRP-4
GOT-2.2
T21B10.3
RNP-6
SOAP-1
MASK-1
SAX-2
SRF-3
Y32H12A.8
DEC-7
C24G6.8
T01B7.5
LARP-1
RDE-1
GEX-2
ZNF-598
LEO-1
Y82E9BR.18
UFD-2
PFD-2
EHBP-1
HIL-4
NHR-35
UCP-4
CPT-4
CHD-7
SEC-31
GOLG-4
REP-1
ITR-1
CCCT-1
URB-1
RSD-6
RME-6
PNG-1
COGC-5
AMPH-1
CPNA-1
EAT-4
T20B12.3
FBXL-3
DNJ-27
PDE-4
FCE-1
UNC-104
F58B3.6
ZFR-1
DDX-46
PFUT-1
C14B9.8
LIN-15B
W03F9.1
MRP-2
TBA-8
EDC-3
TMEM-135
DHS-5
APB-3
K07F5.14
UFBP-1
PKC-2
RHO-1
CPSF-3
SKR-4
PALS-32
PPM-1.G
HSR-9
DENN-4
PEZO-1
ESYT-2
SNX-6
CDC-5L
SEC-3
VARS-1
SAGO-1
EKL-4
Y51A2D.18
DGN-1
NDX-9
PALS-27
WDR-62
ALDO-2
DNC-2
PDPR-1
UGT-21
HGRS-1
Y71H2B.5
PAIC-1
GLY-3
UAF-1
MCM-7
SPOT-1
B0464.6
LYS-10
DHS-20
TCC-1
C56A3.5
LET-355
CYP-13A5
SEC-16A.1
TRR-1
PRX-1
IFET-1
F55F10.1
INTS-11
C37H5.5
CKC-1
KLP-12
UNC-16
ALKB-8
RFL-1
F40F8.11
ATH-1
CCNK-1
UGT-12
PALS-28
HECD-1
EIF-2BDELTA
LEA-1
Y61A9LA.10
PQN-53
NDX-4
Y37E11B.5
PRP-3
KLP-4
THOC-2
PSD-1
AHO-3
UBR-5
ARP-11
MAX-2
PFN-2
RAGC-1
TRMT-6
EGL-3
PLIN-1
SMA-9
UFL-1
F16B12.6
DNJ-16
NTL-4
MCM-3AP
TPA-1
H40L08.1
CDK-12
ATG-3
MAC-1
MOG-1
Y42H9AR.1
MDT-17
Y34B4A.4
APD-3
RBM-28
ACOX-1.2
F13G3.10
Y14H12B.1
DDN-1
NPP-3
FLN-2
PTPN-22
RPA-2
NATH-10
NPP-24
MRPS-2
FASK-1
PAK-1
NPP-9
PAD-1
C06E1.9
CHD-3
MRPS-26
SAPS-1
HMP-1
ERO-1
F55A12.5
SEC-16A.2
C30H6.9
SBP-1
Y71F9AL.12
CYN-4
DCAF-1
UTX-1
GBF-1
DTMK-1
PRX-14
RPC-2
Y71H2AM.20
M02H5.8
ACL-7
HAT-1
C46H11.2
RAD-23
PRO-2
LMD-3
B
HIL-3
CNNM-3
PUD-2.2
HIL-2
Y55F3BR.6
RCS-1
TRMT-6
CPS-6
ARP-11
Y94H6A.10
PCYT-2.1
HRPF-1
VPS-52
F13G3.10
TTH-1
T21B10.3
NHR-46
C49A9.5
NHR-35
F27C1.6
SAGO-2
PHDH-1
ZNF-622
WDR-62
PAFO-1
F39C12.1
UFC-1
GPI-1
NPP-7
C01H6.4
HLB-1
EKL-1
SNAP-29
IPLA-1
Y49E10.21
F54C9.9
C16C10.8
ALH-11
BICD-1
SNB-2
F49E2.2
GTF-2F1
COGC-3
C
PKC-2
CLP-4
F41E6.5
CDK-1
USP-5
PUD-2.2
DID-2
LET-92
ADSL-1
OBR-4
ZNF-598
F26E4.3
IFET-1
EIF-2BGAMMA
CLC-6
PPW-1
H14E04.2
YKT-6
LYS-10
SAGO-2
BPNT-1
MSA-1
CAR-1
F09F7.5
KIN-10
F37A4.1
GST-26
EDC-3
LET-413
M04C3.2
SEC-12
GST-20
D
ATG-5
SEC-12
C25F9.4
CPSF-4
NHR-1
ADSL-1
NATC-2
DDX-19
CAR-1
LET-2
BCMO-2
ZTF-4
NRDE-3
VSRA-1
M05D6.2
RAB-33
F09F7.5
TTR-24
H14E04.2
DID-2
F58A6.1
OBR-4
PFAS-1
Y54E5A.5
KIN-2
BPNT-1

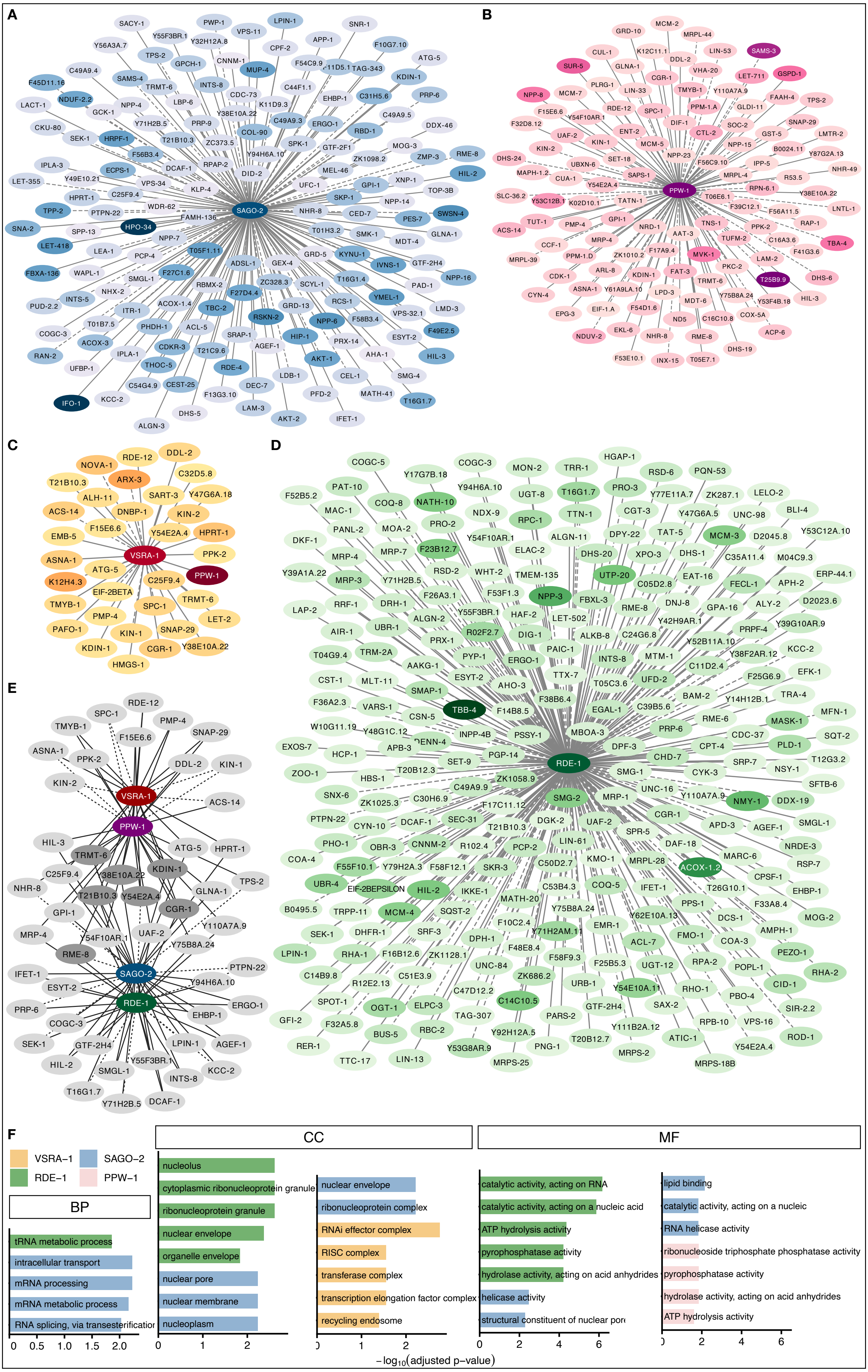


A
SACY-1
PWP-1
LPIN-1
SNR-1
VPS-11
Y55F3BR.1
Y32H12A.8
APP-1
F10G7.10
Y56A3A.7
CPF-2
TPS-2
GPCH-1
CNNM-1
MUP-4
F54C9.9
F11D5.1
TAG-343
ATG-5
C49A9.4
SAMS-4
TRMT-6
INTS-8
C44F1.1
KDIN-1
F45D11.16
NDUF-2.2
CDC-73
EHBP-1
C31H5.6
PRP-6
LACT-1
GCK-1
NPP-4
LBP-6
K11D9.3
Y38E10A.22
C49A9.3
ERGO-1
C49A9.5
CKU-80
Y71H2B.5
PRP-9
COL-90
RBD-1
DDX-46
SEK-1
HRPF-1
T21B10.3
ZC373.5
SPK-1
GTF-2F1
MOG-3
F56B3.4
Y94H6A.10
ZK1098.2
ZMP-3
RME-8
IPLA-3
ECPS-1
DCAF-1
RPAP-2
DID-2
MEL-46
HIL-2
LET-355
Y49E10.21
VPS-34
KLP-4
UFC-1
GPI-1
XNP-1
TOP-3B
HPRT-1
C25F9.4
SKP-1
NPP-14
TPP-2
PTPN-22
WDR-62
FAMH-136
SAGO-2
NHR-8
CED-7
PES-7
SWSN-4
SNA-2
SPP-13
HPO-34
T01H3.2
SMK-1
GLNA-1
LET-418
NPP-7
MDT-4
LEA-1
PCP-4
T05F1.11
GRD-5
KYNU-1
IVNS-1
GTF-2H4
FBXA-136
WAPL-1
SMGL-1
F27C1.6
ADSL-1
GEX-4
T16G1.4
NPP-16
NHX-2
RBMX-2
F27D4.4
ZC328.3
SCYL-1
PAD-1
PUD-2.2
INTS-5
YMEL-1
ITR-1
ACOX-1.4
TBC-2
GRD-13
RCS-1
LMD-3
T01B7.5
RSKN-2
NPP-6
F58B3.4
VPS-32.1
COGC-3
PHDH-1
ACL-5
SRAP-1
HIP-1
PRX-14
ESYT-2
F49E2.5
ACOX-3
CDKR-3
T21C9.6
AGEF-1
RAN-2
IPLA-1
AKT-1
AHA-1
HIL-3
UFBP-1
THOC-5
RDE-4
C54G4.9
CEST-25
LDB-1
CEL-1
SMG-4
DEC-7
IFO-1
KCC-2
F13G3.10
PFD-2
MATH-41
T16G1.7
DHS-5
LAM-3
AKT-2
IFET-1
ALGN-3
B
MCM-2
GRD-10
MRPL-44
CUL-1
K12C11.1
LIN-53
SAMS-3
DDL-2
SUR-5
GLNA-1
VHA-20
LET-711
GSPD-1
CGR-1
PLRG-1
LIN-33
TMYB-1
Y110A7A.9
NPP-8
MCM-7
FAAH-4
TPS-2
RDE-12
SPC-1
PPM-1.A
GLDI-11
F15E6.6
Y54F10AR.1
F32D8.12
DIF-1
SOC-2
SNAP-29
UAF-2
ENT-2
CTL-2
GST-5
LMTR-2
KIN-1
MCM-5
NPP-15
B0024.11
KIN-2
Y87G2A.13
DHS-24
UBXN-6
SET-18
NPP-23
F56C9.10
IPP-5
NHR-49
MAPH-1.2
CUA-1
SAPS-1
MRPL-4
R53.5
Y54E2A.4
PPW-1
RPN-6.1
Y38E10A.22
SLC-36.2
Y53C12B.1
K02D10.1
TATN-1
T06E6.1
F39C12.1
F56A11.5
LNTL-1
TUT-1
PMP-4
GPI-1
NRD-1
TNS-1
PPK-2
RAP-1
ACS-14
AAT-3
TUFM-2
C16A3.6
TBA-4
CCF-1
MRP-4
F17A9.4
F41G3.6
MRPL-39
PPM-1.D
ZK1010.2
MVK-1
LAM-2
ARL-8
PKC-2
CDK-1
KDIN-1
FAT-3
TRMT-6
T25B9.9
DHS-6
CYN-4
ASNA-1
Y61A9LA.10
LPD-3
MDT-6
Y75B8A.24
Y53F4B.18
HIL-3
EPG-3
EIF-1.A
F54D1.6
ND5
C16C10.8
COX-5A
NDUV-2
EKL-6
NHR-8
RME-8
ACP-6
DHS-19
F53E10.1
INX-15
T05E7.1
C
DDL-2
RDE-12
NOVA-1
C32D5.8
T21B10.3
ARX-3
ALH-11
SART-3
Y47G6A.18
ACS-14
DNBP-1
KIN-2
F15E6.6
Y54E2A.4
HPRT-1
EMB-5
VSRA-1
PPK-2
ASNA-1
ATG-5
C25F9.4
PPW-1
K12H4.3
EIF-2BETA
TMYB-1
SPC-1
TRMT-6
PMP-4
LET-2
PAFO-1
KIN-1
SNAP-29
KDIN-1
CGR-1
Y38E10A.22
HMGS-1
D
HGAP-1
COGC-5
COGC-3
MON-2
TRR-1
RSD-6
PQN-53
Y17G7B.18
PAT-10
Y94H6A.10
UGT-8
T16G1.7
PRO-3
Y77E11A.7
ZK287.1
LELO-2
F52B5.2
MAC-1
COQ-8
NATH-10
NDX-9
RPC-1
TTN-1
CGT-3
Y47G6A.5
UNC-98
BLI-4
PANL-2
MOA-2
PRO-2
Y54F10AR.1
ALGN-11
DPY-22
TAT-5
MCM-3
D2045.8
Y53C12A.10
DKF-1
MRP-4
MRP-7
F23B12.7
ELAC-2
DHS-20
XPO-3
DHS-1
C35A11.4
M04C9.3
Y39A1A.22
MRP-3
Y71H2B.5
RSD-2
WHT-2
TMEM-135
UTP-20
C05D2.8
EAT-16
FECL-1
APH-2
ERP-44.1
LAP-2
RRF-1
DRH-1
F26A3.1
F53F1.3
NPP-3
FBXL-3
RME-8
DNJ-8
GPA-16
ALY-2
D2023.6
AIR-1
UBR-1
ALGN-2
Y55F3BR.1
HAF-2
LET-502
Y42H9AR.1
PRPF-4
Y39G10AR.9
PRX-1
R02F2.7
DIG-1
ALKB-8
C24G6.8
Y52B11A.10
T04G9.4
TRM-2A
PYP-1
ERGO-1
PAIC-1
INTS-8
MTM-1
Y38F2AR.12
KCC-2
AAKG-1
C11D2.4
CST-1
MLT-11
ESYT-2
AHO-3
TTX-7
T05C3.6
UFD-2
F25G6.9
EFK-1
SMAP-1
F36A2.3
VARS-1
F38B6.4
BAM-2
Y14H12B.1
TRA-4
CSN-5
TBB-4
F14B8.5
EGAL-1
C39B5.6
RME-6
MASK-1
MFN-1
W10G11.19
Y48G1C.12
INPP-4B
PSSY-1
MBOA-3
PRP-6
CDC-37
SQT-2
EXOS-7
HCP-1
APB-3
DENN-4
DPF-3
CPT-4
PLD-1
ZOO-1
HBS-1
T20B12.3
SET-9
PGP-14
RDE-1
CHD-7
SRP-7
NSY-1
T12G3.2
SMG-1
CYK-3
SFTB-6
SNX-6
ZK1025.3
C30H6.9
C49A9.9
ZK1058.9
SMG-2
MRP-1
UNC-16
Y110A7A.9
NMY-1
DDX-19
F17C11.12
PTPN-22
CYN-10
DCAF-1
SEC-31
T21B10.3
DGK-2
UAF-2
CGR-1
APD-3
AGEF-1
SMGL-1
SPR-5
PHO-1
OBR-3
CNNM-2
R102.4
PCP-2
LIN-61
DAF-18
NRDE-3
COA-4
F55F10.1
Y79H2A.3
F58F12.1
SKR-3
C50D2.7
KMO-1
MRPL-28
ACOX-1.2
MARC-6
RSP-7
UBR-4
EIF-2BEPSILON
HIL-2
IKKE-1
C53B4.3
COQ-5
IFET-1
T26G10.1
CPSF-1
EHBP-1
B0495.5
TRPP-11
MCM-4
SQST-2
MATH-20
Y75B8A.24
PPS-1
F33A8.4
SEK-1
DHFR-1
SRF-3
F10C2.4
Y71H2AM.11
EMR-1
Y62E10A.13
DCS-1
MOG-2
DPH-1
ACL-7
FMO-1
COA-3
AMPH-1
LPIN-1
RHA-1
F16B12.6
ZK1128.1
F48E8.4
F58F9.3
PEZO-1
UNC-84
F25B5.3
UGT-12
RPA-2
POPL-1
C14B9.8
R12E2.13
C51E3.9
ZK686.2
URB-1
Y54E10A.11
RHO-1
CID-1
RHA-2
SPOT-1
C47D12.2
C14C10.5
GTF-2H4
SAX-2
PBO-4
SIR-2.2
GFI-2
F32A5.8
OGT-1
ELPC-3
TAG-307
PARS-2
Y111B2A.12
RPB-10
VPS-16
RER-1
BUS-5
RBC-2
Y92H12A.5
T20B12.7
ATIC-1
ROD-1
Y53G8AR.9
PNG-1
MRPS-2
Y54E2A.4
TTC-17
LIN-13
MRPS-25
MRPS-18B
E
RDE-12
SPC-1
TMYB-1
PMP-4
SNAP-29
F15E6.6
ASNA-1
PPK-2
DDL-2
KIN-1
KIN-2
VSRA-1
ACS-14
PPW-1
HIL-3
ATG-5
HPRT-1
TRMT-6
C25F9.4
Y38E10A.22
KDIN-1
NHR-8
T21B10.3
Y54E2A.4
GLNA-1
TPS-2
GPI-1
CGR-1
MRP-4
Y54F10AR.1
UAF-2
Y110A7A.9
Y75B8A.24
RME-8
IFET-1
SAGO-2
PTPN-22
ESYT-2
Y94H6A.10
PRP-6
RDE-1
ERGO-1
COGC-3
EHBP-1
SEK-1
GTF-2H4
LPIN-1
AGEF-1
HIL-2
SMGL-1
Y55F3BR.1
INTS-8
KCC-2
T16G1.7
Y71H2B.5
DCAF-1
F
VSRA−1
SAGO−2
RDE−1
PPW−1
BP
tRNA metabolic process
intracellular transport
mRNA processing
mRNA metabolic process
RNA splicing, via transesterification
0 0.5 1.0 1.5 2.0
CC
nucleolus
cytoplasmic ribonucleoprotein granule
ribonucleoprotein granule
nuclear envelope
organelle envelope
nuclear pore
nuclear membrane
nucleoplasm
0 1 2
nuclear envelope
ribonucleoprotein complex
RNAi effector complex
RISC complex
transferase complex
transcription elongation factor complex
recycling endosome
0 1 2
MF
catalytic activity, acting on RNA
catalytic activity, acting on a nucleic acid
ATP hydrolysis activity
pyrophosphatase activity
hydrolase activity, acting on acid anhydrides
helicase activity
structural constituent of nuclear pore
0 2 4 6
lipid binding
catalytic activity, acting on a nucleic
RNA helicase activity
ribonucleoside triphosphate phosphatase activity
pyrophosphatase activity
hydrolase activity, acting on acid anhydrides
ATP hydrolysis activity
0 2 4 6
$-\log_{10}$(adjusted p−value)
